# Cadmium mimics calcium but destabilizes human recoverin: structural and thermodynamic consequences of myristoylation and metal binding

**DOI:** 10.64898/2026.12.04.771397

**Authors:** Carmen Longo, Liza Burgassi, Valerio Marino, Valentina Monaci, Rieke Wellpott, Gabriele Olivieri, Rebecca Del Conte, Giuditta Dal Cortivo, Karl-Wilhelm Koch, Francesca Cantini, Daniele Dell’Orco

**Affiliations:** Department of Neurosciences, Biomedicine and Movement Sciences, University of Verona, Verona, Italy; Magnetic Resonance Center, Department of Chemistry, University of Florence, Sesto Fiorentino, Italy; Department of Neuroscience, Biochemistry Group, Carl von Ossietzky Universität Oldenburg, Oldenburg, Germany

**Keywords:** Human recoverin, Neuronal calcium sensor, Myristoyl switch, Cadmium, NMR spectroscopy, Calcium binding, Phototransduction

## Abstract

Recoverin is a myristoylated neuronal calcium sensor that controls rhodopsin desensitization in photoreceptors. Available data refer almost exclusively to the bovine ortholog. Here we combine calorimetric, spectroscopic and solution NMR approaches to characterize human recoverin in its myristoylated (mRec) and non-myristoylated (nmRec) forms, and to compare Ca^2+^ with the toxic surrogate Cd^2+^. NMR shows that the two functional EF-hands of nmRec are filled sequentially, EF-3 first (K_D_ = 1.2 µM) and then EF-2 (K_D_ = 17.4 µM), and that myristoylation reorganizes the Ca^2^+-free state, locking the N-terminal region into a compact conformation. Accordingly, mRec binds Ca^2+^ with a higher apparent affinity than nmRec (K_D_ = 1.41 vs 8.12 µM) and with a favorable entropic contribution, at variance with the bovine ortholog. Cd^2+^ occupies EF-3 and elicits structural changes comparable to those of Ca^2^+, but ^113^Cd NMR reveals a single resonance at 15.5 ppm, well downfield of hepta-coordinated Cd^2+^ in calcium sites, indicating a coordination sphere different from that of Ca^2+^, likely completed by chloride. Cd^2+^ also lowers the mRec melting temperature by ∼12 °C and promotes aggregation. Above EF-hand stoichiometry, Cd^2+^ additionally coordinates a cysteine thiol, as shown by a thiolate-to-Cd^2+^ charge transfer band absent in Ca^2+^ titrations, within an N-terminal cluster containing C29, a cysteine replaced by serine in bovine recoverin. Cadmium therefore reproduces the conformational response to calcium through a different coordination chemistry, while compromising its stability. Since cadmium accumulates in the human retina, these data outline how a heavy metal may perturb photoreceptor calcium signaling.

**Highlights:**

- Solution NMR resolves sequential Ca^2+^ binding to EF-3 and EF-2 in human recoverin
- Myristoylation reshapes the apo state and raises apparent Ca^2+^ affinity
- Cd^2+^ mimics the Ca^2+^-induced conformational change but destabilizes the protein
- Excess Cd^2+^ binds a cysteine thiol outside the canonical EF-hand sites
- The GRK1 peptide increases sensitivity of human recoverin to both cations

## 1. Introduction

Recoverin is a 23 kDa neuronal calcium sensor (NCS) expressed in vertebrate photoreceptors, where it contributes to the regulation of the phototransduction cascade. It consists of two domains, each containing a pair of EF-hand motifs, of which only EF-2 and EF-3 are functional and bind Ca^2+^.^1^ The N-terminus of the protein is myristoylated,^2^ with important functional consequences: in the Ca^2+^-free state the acyl chain is sequestered in a hydrophobic pocket,^3^ and Ca^2+^ binding triggers its extrusion together with a reorientation of the two domains, the so-called Ca^2+^-myristoyl switch.^4^ The exposed myristoyl group anchors the protein to rod outer segment disc membranes, while the hydrophobic groove that becomes accessible accommodates the amphipathic N-terminal helix of rhodopsin kinase (GRK1).^5–6^ Through this Ca^2+^-dependent interaction, recoverin inhibits GRK1 in the dark and releases it when the intracellular Ca^2+^ concentration drops upon illumination, thereby contributing to the timely shut-off of the visual cascade and to light adaptation.^7–9^

A long-standing question concerns the quantitative match between this mechanism and the Ca^2+^ dynamics of the photoreceptor. The apparent Ca^2+^ affinity of myristoylated recoverin in aqueous solution is in the micromolar range (K_D_ ≈ 17–18 µM),^1^ whereas the free Ca^2+^ concentration in rods varies within a sub-micromolar window.^10^ Recent work on the bovine protein showed that neither the GRK1 target nor the disc membrane alone is sufficient to reconcile this discrepancy, and that only their simultaneous presence shifts the conformational transition into the physiological range, with high cooperativity.^11^ The energetics of the Ca^2+^-myristoyl switch, and the way the myristoyl group tunes the response of the protein, are therefore central to its function.

Almost all this knowledge derives from the bovine ortholog. Studies on human recoverin are scarce: the protein has been characterized in the context of an alanine-scanning analysis of its structural clusters, which assessed thermal stability, membrane binding and the regulation of rhodopsin phosphorylation,^12^ and a crystal structure of the non-myristoylated protein has been deposited without an associated publication (PDB 2D8N). Human and bovine recoverin share 87.1% sequence identity (94.1% similarity; pairwise global alignment, **Table S1**), differing at 24 positions, with two additional residues at the bovine C-terminus. The substitutions are unevenly distributed: they are absent from the Ca^2+^-coordinating loop of EF-3, but cluster in the EF-1 and EF-4 regions and in the C-terminal segment, a variable regulatory element that tunes the Ca^2+^ sensitivity and target recognition of NCS proteins.^13^ Whether these differences translate into distinct quantitative properties of the human protein has not been tested.

EF-hand loops can accommodate divalent cations other than Ca^2+^ and Mg^2+^, and this promiscuity provides a molecular entry point for toxic heavy metals into Ca^2+^-signaling pathways. In bovine recoverin, Cd^2+^ was shown to be coordinated by the conserved glutamate at position 12 of the EF-hand loops in such a bidentate fashion as Ca^2+^ is, and to promote myristoyl extrusion and membrane association.^14^ Cadmium is of particular interest for the retina: it is released by cigarette smoke and industrial activities, accumulates in ocular tissues with age, reaches about twice the concentration in the retinas of smokers compared with non-smokers, and is found at higher levels in retinal tissues from eyes affected by age-related macular degeneration than in unaffected eyes.^15^ Despite this, the structural consequences of Cd^2+^ binding to recoverin, and in particular to the human protein, have not been characterized.

Here we provide an integrated characterization of human recoverin in solution, in both its myristoylated and non-myristoylated forms, combining isothermal titration calorimetry, circular dichroism, intrinsic and extrinsic fluorescence, dynamic light scattering and solution NMR spectroscopy, including ^15^N relaxation measurements and ^113^Cd NMR. Because the physiological role of recoverin relies on the fidelity with which it converts a change in Ca^2+^ concentration into a conformational response, a cation that reproduces Ca^2+^ binding while altering the stability of the sensor represents a specific functional threat; we therefore analyzed Ca^2+^ and Cd^2+^ in parallel, under identical experimental conditions. We describe the thermodynamics of Ca^2+^ binding and the sequential occupancy of the two functional EF-hands, define how myristoylation reshapes the Ca^2+^-free state and the energetics of the switch, and characterize the structural effects of Cd^2+^ on the protein and on its recognition of the GRK1(1–25) peptide.

To the best of our knowledge, this is the first comprehensive characterization of the structural effects of Cd^2+^ on human recoverin, and the first residue-resolved characterization of the human protein in solution in both forms.

## 2. Materials and methods

### 2.1. Materials

Tris, KCl, NaCl, CaCl_2_ dihydrate, CdCl_2_, MgCl_2_, DTT, EGTA, NH_4_HCO_3_, myristic acid, ampicillin, kanamycin, IPTG, lysozyme, 8-anilino-1-naphthalenesulfonic acid (ANS), acetonitrile, trifluoroacetic acid, cOmplete EDTA-free protease inhibitor cocktail and the C18 reversed-phase HPLC column (LiChrospher® 100, 5 µm) were purchased from Merck (Darmstadt, Germany). LB broth and DNase I were from Thermo Fisher Scientific (Waltham, MA, USA). HiPrep Phenyl HP 16/10, Superdex 75 pg 16/60 and Sephacryl S-100 HR columns were from Cytiva. Chelex 100 was from Bio-Rad (Hercules, CA, USA) and Sigma-Aldrich. ¹⁵NH₄Cl, ¹³C-D-glucose and ¹¹³CdCl₂ were from Cambridge Isotope Laboratories, and n-octyl-β-D-glucopyranoside (OG) from Merck. The same peptide used for the bovine ortholog^11^ encompassing the first 25 amino acids of GRK1 (sequence: MDFGSLETVVANSAFIAARGSFDAS + a neutral electric charge tag (DGKGDK) at the C-terminal for increased solubility^16^) was purchased from GenScript, with a 97.1% purity, as assessed by HPLC. Peptide mass was estimated by amino acid analysis following acid hydrolysis.

### 2.2. Protein expression and purification

The cDNA encoding human recoverin (UniProt P35243) was cloned into a pET11a vector (ampicillin resistance), yielding a construct encoding the 200-residue wild-type protein. The resulting construct was purchased from GenScript. Non-myristoylated recoverin (nmRec) was expressed in E. coli BL21(DE3) cells. Myristoylated recoverin (mRec) was obtained by co-transforming the same strain with the pBB131 plasmid encoding S. cerevisiae N-myristoyltransferase (kanamycin resistance). Unlabeled proteins were expressed in LB broth. Uniformly ^15^N- or ¹³C/^15^N-labeled proteins were expressed in M9 minimal medium containing 1.2 g/L ^15^NH_4_Cl and 3.0 g/L ¹³C-D-glucose (or unlabeled glucose for ^15^N-only samples). Cultures were grown at 37 °C and 180 rpm with 100 µg/mL ampicillin, plus 30 µg/mL kanamycin for mRec. For mRec, myristic acid was added to 50 µg/mL at OD_600_ = 0.4. Expression was induced with 1 mM IPTG at OD_600_ = 0.6 and carried out for 4 h at 37 °C.

Harvested cells were resuspended in 50 mM Tris-HCl pH 7.5, 1 mM MgCl_2_, 1 mM DTT, protease inhibitor cocktail, 5 U/mL DNase I and 0.1 mg/mL lysozyme, incubated for 30 min at room temperature, and lysed by sonication on ice. After centrifugation (30000× g, 30 min, 4 °C) and filtration (0.45 µm), the supernatant was supplemented with 1.5 mM CaCl_2_ and loaded onto a HiPrep Phenyl HP 16/10 column equilibrated with 50 mM Tris-HCl pH 7.5, 1.5 mM CaCl_2_, 1 mM DTT. Recoverin was eluted in one step with 50 mM Tris-HCl pH 7.5, 3 mM EGTA, 1 mM DTT and further purified by size-exclusion chromatography. NMR samples were purified on a Superdex 75 pg 16/60 in 20 mM Tris-HCl pH 7.1, 150 mM NaCl, 1 mM DTT, then flash-frozen and stored at −80 °C. Samples for all other experiments were purified on a Sephacryl S-100 HR in 50 mM NH_4_HCO_3_, then lyophilized and stored at −80 °C. Purity was assessed by SDS-PAGE.

The degree of myristoylation was assessed for each preparation and ranged between ∼75% and ∼90%. For the batches used in spectroscopic, calorimetric and DLS experiments, it was determined by reversed-phase HPLC on a C18 column as previously described^17^ (∼75%). For isotopically labeled samples used for NMR, the degree of myristoylation was estimated by ¹H-^15^N HSQC spectra by comparing the peak volumes of amide resonances well-resolved for the myristoylated and non-myristoylated species, respectively. This analysis indicated that only 50-60% of recombinant recoverin (mRec) was myristoylated when the protein was produced in M9 minimal medium. In order to increase the percentage of myristoylation in the ^15^N or ^13^C/^15^N-labeled samples, an optimized expression protocol was developed. The concentration of myristic acid was increased from 50 to 100 mg/L and we grew the culture overnight at 30 °C. NMR analysis of samples obtained with the optimized protocol showed a substantial increase in myristoylation efficiency, with at least 90% of the recombinant protein present in the myristoylated form.

### 2.3. Decalcification and metal stock solutions

Lyophilized proteins were dissolved in decalcified working buffer (20 mM Tris-HCl pH 7.5, 150 mM KCl) and further decalcified on a self-packed gravity-flow Chelex 100 column (Bio-Rad). All buffers were treated with Chelex 100 before use. For NMR, apo samples were obtained by adding 3 mM EGTA to the purified protein, followed by buffer exchange on Chelex 100 (sodium form, Sigma-Aldrich). Residual Ca²⁺ was quantified with a Br_2_-BAPTA absorbance assay.^18^ CaCl_2_ and CdCl_2_ stock solutions were prepared in decalcified buffer. ¹¹³CdCl_2_ was dissolved in 20 mM Tris-HCl pH 7.1, 150 mM NaCl.

### 2.4. Isothermal titration calorimetry

ITC measurements were performed at 25 °C on a MicroCal PEAQ-ITC (Malvern Panalytical) using a 300 µL sample cell. Decalcified nmRec or mRec (30–40 µM) in 5 mM Tris-HCl pH 7.5 was titrated with 40 injections of 0.75 mM (nmRec) or 1 mM (mRec) CaCl_2_ prepared in the same buffer. Each injection delivered 1 µL over 2 s, except for the first one (0.4 µL over 0.8 s), which was discarded from the analysis; injections were spaced by 150 s and the stirring speed was set to 500 rpm. Heats of dilution were determined by titrating CaCl_2_ into buffer and subtracted from the protein titrations (**Fig. S1C**). Integrated isotherms were fitted to a one-set-of-sites model with the MicroCal PEAQ-ITC Analysis Software, yielding the stoichiometry (N), the dissociation constant (K_D_) and the binding enthalpy (ΔH). The free energy and entropic contribution were derived as ΔG = RT ln K_D_ and −TΔS = ΔG − ΔH. Data are reported as mean ± SEM of n = 3 (nmRec) and n = 4 (mRec) independent titrations.

### 2.5. Circular dichroism spectroscopy and metal titrations

CD spectra were recorded at 25 °C on a J-710 spectropolarimeter (Jasco) equipped with a Peltier-controlled cell holder (bandwidth 1 nm, scan speed 50 nm/min, response time 4 s, 5 accumulations). Quartz cuvettes of 1 cm and 0.1 cm path length were used for the near-UV (250–320 nm) and far-UV (200–250 nm) regions, respectively. Protein concentrations were 25–30 µM (near-UV) and 9 µM (far-UV) in decalcified working buffer, and buffer spectra were subtracted.

Near-UV Ca²⁺ titrations (0–1000 µM CaCl_2_) were monitored at 292 nm for nmRec and at 277 nm for mRec. Cd²⁺ titrations of mRec were followed in the far-UV as the θ_222_/θ_208_ ratio (0–283 µM CdCl_2_) and in the near-UV at 277 and 252 nm (0–700 µM CdCl_2_). Where indicated, titrations were carried out in the presence of the GRK1(1–25) peptide at a Rec:peptide molar ratio of 1:1.5. Signals were normalized as θ_norm_ = (θ_λ_ − θ_min_)/(θ_max_ − θ_min_), where θ_min_ and θ_max_ are the ellipticities at the lowest and highest metal concentrations. Normalized data were fitted to a four-parameter Hill equation

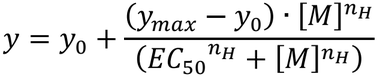

yielding the half-maximal effective metal concentration (EC_50_) and the Hill coefficient (n_H_). Data points showing signs of aggregation at high Cd^2+^ concentrations were excluded from the fits, as indicated in the figure legends. Data are reported as mean ± SEM of 3–6 independent titrations.

Titrations were performed without metal buffers, and EC_50_ values refer to the total metal concentration. This design was adopted to allow a direct comparison between Ca^2+^ and Cd^2+^, since chelators such as EGTA bind Cd^2+^ with much higher affinity than Ca^2+^, and buffered Cd^2+^ titrations would have required modelling multiple coupled metal–chelator–protein equilibria. Accordingly, EC_50_ and n_H_ values were used as operational descriptors for internal comparisons between ligands and conditions, and not as estimates of intrinsic binding affinity or cooperativity. Because far-UV titrations were carried out at a lower protein concentration (9 µM) than near-UV titrations (25–30 µM), EC_50_ values obtained in the two spectral regions are not directly comparable.

### 2.6. UV difference spectroscopy

Absorption spectra were recorded at 25 °C on a Jasco V-650 spectrophotometer in 1 cm quartz cuvettes over the 220–350 nm range, using 12.6 µM mRec in decalcified working buffer without reducing agents. Aliquots of CaCl_2_ or CdCl_2_ were added stepwise from 1 mM and 10 mM stocks prepared in the same buffer, keeping the cumulative dilution below 5%. For each titration point, difference spectra were computed by subtracting from the spectrum of the protein–metal sample both the spectrum of the metal in buffer and that of the protein diluted with equivalent volumes of buffer, and correcting for dilution. Spectra were normalized to the 320–350 nm region to account for residual scattering. The number of thiolate–Cd^2+^ bonds was estimated from the amplitude of the 240 nm band using a molar absorptivity of ∼5,500–6,000 M^−1^ cm^−1^ per bond.^19^

### 2.7. Thermal denaturation

Thermal unfolding was monitored by far-UV CD at 208 nm from 20 to 96 °C at 1 °C/min, using 7– 10 µM protein in decalcified working buffer. Measurements were carried out on the apo form (500 µM EGTA), in the presence of 100 µM CaCl_2_ or 100 µM CdCl_2_, and after sequential addition of both ions (100 µM each, in either order). Unfolding curves were fitted to a two-state model with linear pre- and post-transition baselines^20^:

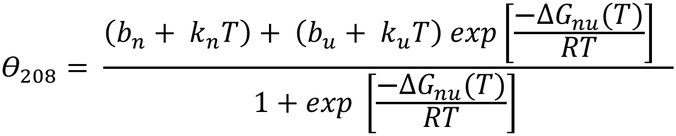

Where n and u refer to the native and unfolded states, respectively, b are the baseline values, k are the slopes and ΔG_nu_ is the free energy of the folded-to-unfolded transition, which can be expressed as a function of the variations in van’t Hoff enthalpy (ΔH) and heat capacity (ΔC_p_) as follows:

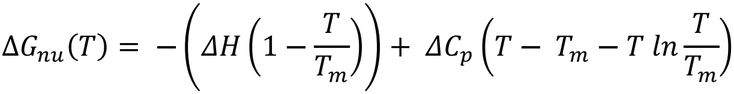

The estimated melting temperature (T_m_) are reported in Table S3 with the standard errors of the fit.

Since thermal unfolding was not fully reversible under all conditions tested, the reported melting temperatures are apparent values.

### 2.8. Intrinsic tryptophan and ANS fluorescence

Fluorescence spectra were recorded at 25 °C on a Jasco FP-750 spectrofluorometer in a 1 cm quartz cuvette (excitation and emission bandwidth 5 nm, data pitch 1 nm, scan speed 125 nm/min, 3 accumulations), and buffer spectra were subtracted. Intrinsic Trp emission (300–380 nm, λ_ex_ = 290 nm) was recorded on 1 µM mRec in the apo state, after sequential additions of 16.6 µM CaCl_2_ and 11.6 µM CdCl_2_ in either order, and after addition of 100 µM EGTA to test reversibility. ANS emission (400–650 nm, λ_ex_ = 380 nm) was recorded on 2 µM mRec in the presence of 30 µM ANS after 3 min of incubation in the dark in the apo state, after sequential additions of 33.2 µM CaCl_2_ and 23.2 µM CdCl_2_ in both orders, and after addition of 200 µM EGTA to test reversibility.

### 2.9. Dynamic light scattering

DLS measurements were performed at 25 °C on a Zetasizer Nano-S (Malvern) in disposable polystyrene cuvettes (viscosity 0.8872 cP, refractive index 1.33). mRec (21–36 µM) in decalcified working buffer was filtered through a 0.02 µm Anotop filter. Apo and Ca²⁺-bound mRec (protein:Ca²⁺ 1:20) were measured in the absence and in the presence of CdCl_2_ at mRec:Cd²⁺ molar ratios of 1:1, 1:2 and 1:6. EGTA was then added to the 1:6 samples at twice the total metal concentration.

### 2.10. NMR spectroscopy

#### 2.10.1. Backbone resonance assignment

Triple-resonance experiments for backbone assignment were recorded on 0.3 mM ¹³C/¹⁵N-labeled nmRec and mRec, in the apo and Ca²⁺-bound forms, in 20 mM Tris-HCl pH 7.1, 150 mM NaCl, 1 mM DTT, 10% D_2_O, at 950 MHz (303 K) and 500 MHz (310 K) on Bruker spectrometers (Table S2). Spectra were processed with TopSpin 4.3 (Bruker) and analyzed with CARA.^21^ Secondary structure was predicted from backbone chemical shifts with TALOS-N.^22^ The backbone chemical shift assignment of mRec and nmRec proteins have been deposited to the BMRB under the following accession numbers: 54043 (apo mRec); 54044 (apo nmRec); 54048 (E-Ca nmRec) and 54047 (Ca-Ca nmRec).

#### 2.10.2. Metal and peptide titrations

Ca^2+^, Cd^2+^ and GRK1(1–25) binding were monitored by ^1^H-^15^N HSQC spectra acquired at 310 K on a Bruker Avance 500 MHz spectrometer. Aliquots of CaCl_2_, CdCl_2_ or peptide were added stepwise to 0.1 mM ^15^N-labeled apo nmRec, E-Ca nmRec or mRec. Where indicated, octyl-glucopyranoside (OG) was added to 25 mM to prevent aggregation of Ca²⁺-bound mRec. Combined chemical shift perturbations were calculated as C.S.P. = √((Δδ^H^)^2^ + (Δδ^15N^/5)^2^/2). We selected those residues for which the weighted shift change is larger than the average value, calculated on all residues, plus a standard deviation.^23^ The K_D_ for Ca^2+^ of the EF-2 binding site, as well as the K_D_ for Ca-Ca nmRec and GRK1(1-25) interaction were both obtained by two-dimensional lineshape analysis with TITAN v1.7.^24^ The error was calculated following the protocol described in ref.^24^, where a bootstrap error analysis method based on resampling of fitting residuals in two-dimensional blocks is used. The Ca^2+^ dissociation constant from the EF-3 binding site was estimated using a competition assay with EGTA chelator. This method was based on monitoring the NMR signals in a series of ^1^H-^15^N HSQC and ^1^H NMR spectra acquired upon addition of increasing amount of EGTA to a ^15^N labelled E-Ca nmRec sample. To assign the signals of free EGTA and Ca^2+^-bound EGTA species, ^1^H NMR spectra were acquired titrating the free chelator (0.9 mM), with increasing amount of Ca^2+^ in in 20 mM Tris-HCl pH 7.1, 150 mM NaCl, 1 mM DTT. For each titration point, the intensities of NMR signals of residues located within EF-3 binding site of apo nmRec and E-Ca nmRec were integrated from the ^1^H-^15^N HSQC spectra, whereas the ^1^H NMR signals of free EGTA and Ca-bound EGTA were derived from the corresponding ^1^H NMR spectra. These data were calculated for all non-overlapping residues which show slow exchange upon EGTA addition between the Ca-bound and the apo forms and provide us with the apparent constant of the following reaction:

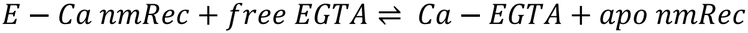

Then, by assuming an apparent dissociation constant for the Ca^2+^-EGTA complex of 214 nM at pH 7.1 at 37°C^25^ we were able to estimate the dissociation constant of the EF-3 binding site.

#### 2.10.3. ^15^N relaxation studies

^15^N R_1_, R_2_ and steady-state {¹H}-^15^N NOE were measured at 310 K and 500 MHz on 0.1 mM ^15^N-labeled samples, using gradient-selected, sensitivity-enhanced pulse sequences with water flip-back.^26^ R_2_ was measured with a CPMG refocusing delay of 450 µs. Relaxation rates were obtained by single-exponential fitting of peak volumes, with errors estimated from duplicate spectra. NOE values were calculated as the ratio of peak volumes recorded with and without ¹H saturation. The estimated average values for ^15^N R_1_, R_2_ and steady-state {¹H}-^15^N NOE values were: 1.64 ± 0.05, 12.7 ± 0.7 , 0.76 ± 0.04; 1.64 ± 0.04, 12.1 ± 0.4 , 0.76 ± 0.04; and 1.72 ± 0.06, 12.5 ± 0.3, 0.75 ± 0.04 for E-Ca nmRec, Ca-Ca nmRec and apo mRec respectively. The ^15^N relaxation experiments performed on Ca-Ca mRec were acquired in the presence of 25 mM octyl-glucopyranoside. In this case the average values for ^15^N R_1_, R_2_ and steady-state {¹H}-^15^N NOE values were: 1.42 ± 0.05, 15.9 ± 0.6, 0.74 ± 0.04 respectively. The overall rotational correlation time (τ_c_) was estimated from the R_2_/R_1_ ratios of residues in regular secondary structure elements and compared with the value predicted by HYDRONMR for the monomeric protein.^27^ In order to predict the hydrodynamic properties of recoverin by HYDRONMR the 3D structures of the human nmRec (PDB: 2D8N) and that one of bovine mRec (PDB: 1LA3) were used.

#### 2.10.4. ^113^Cd NMR spectroscopy

Apo nmRec (0.2 mM) was titrated with a solution of ^113^Cd chloride dissolved in Tris buffer 20 mM, 150 mM NaCl, at pH 7.1. At different protein:metal ratios a ^113^Cd 1D NMR spectrum was carried out and compared with the experiment acquired on ^113^Cd stock dissolved in the same buffer without nmRec. The 1D ^113^Cd NMR spectra were acquired on a Bruker Avance 600 MHz equipped with a BBO (direct observe) probe head with acquisition time 0.58 s, inter-pulse delay of 4.4 s, and 32 k complex points over a 27 kHz spectral window at 310 K.

Due to the wide chemical shift range of ¹¹³Cd, the signal search was performed by stepwise shifting the carrier frequency (o1) across overlapping spectral windows to cover the entire region from +810 ppm to −790 ppm. Chemical shifts are referred vs external 0.1 M Cd(ClO_4_)_2_ [Cd(H_2_O)^2+^] (0 ppm).

### 2.11. Data analysis and statistics

Non-linear fits were performed with Sigmaplot 14.0 (Grafiti LLC, 405 Waverley St, Palo Alto, CA 94301) Unless otherwise stated, data are reported as mean ± SEM of independent experiments, with n specified in the figure and table legends. Errors on T_m_ and on NMR-derived K_D_ values are standard errors of the fit.

## 3. Results

### 3.1. Myristoylation increases the apparent Ca^2+^ affinity of human recoverin and confers cooperativity to its conformational transition

In bovine recoverin, the two functional EF-hands (EF-2 and EF-3) bind Ca^2+^ with micromolar affinity, and N-terminal myristoylation decreases the apparent affinity while making binding cooperative.^1, 16^ To assess whether the human ortholog follows the same behavior, we first characterized Ca^2+^ binding to nmRec and mRec by ITC (**Fig. 1**; **Table 1**; **Fig. S1**). For both forms, Ca^2+^ binding was exothermic and the isotherms were well described by a one-set-of-sites model. The stoichiometry was close to two for nmRec (N = 1.83 ± 0.10) and lower for mRec (N = 1.39 ± 0.24). Unlike the bovine protein, human mRec displayed an approximately 6-fold higher apparent affinity than nmRec (K_D_ = 1.41 ± 0.62 µM vs 8.12 ± 0.88 µM; ΔG = −33.62 ± 1.13 *vs* −29.10 ± 0.26 kJ/mol).

**Fig. 1.**
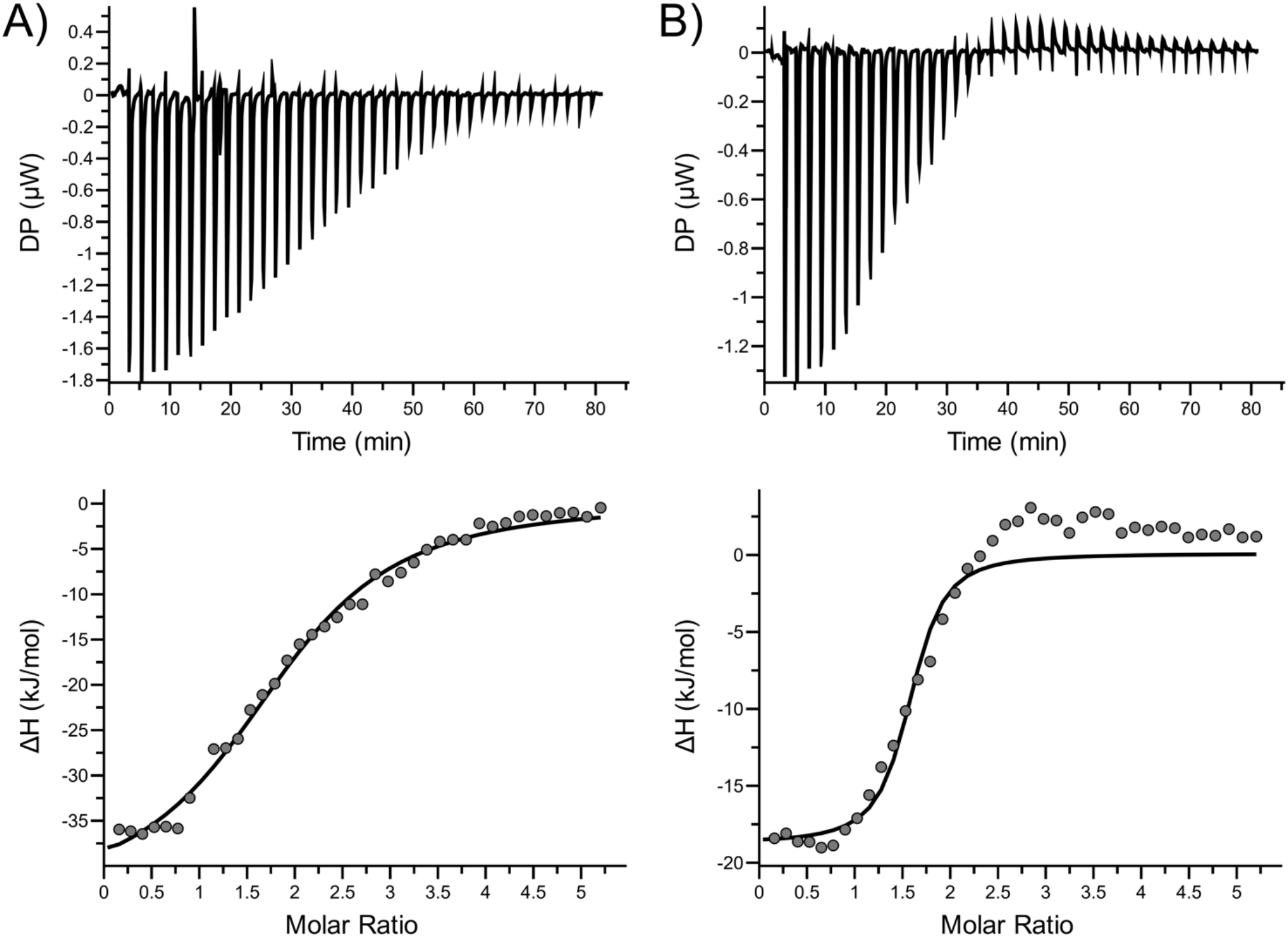
Isothermal titration calorimetry of Ca^2+^ binding to non-myristoylated and myristoylated human recoverin. Ca^2+^-titration of nmRec (A) and mRec (B). Top: raw thermogram (differential power, DP, vs time). Bottom: integrated heats per injection, normalized per mole of injectant and corrected for the heat of dilution, as a function of the Ca^2+^/protein molar ratio. The solid line is the best fit to a one-set-of-sites model. Thermodynamic parameters are reported in Table 1.

**Table 1.** Thermodynamic parameters of Ca^2+^ binding to human nmRec and mRec determined by ITC at 25 °C. Stoichiometry (N), dissociation constant (K_D_), enthalpy (ΔH), entropic contribution (−TΔS) and Gibbs free energy (ΔG) were obtained by fitting the isotherms to a one-set-of-sites model. ΔH, −TΔS and ΔG are expressed in kJ/mol. Values are mean ± SEM of n = 3 (nmRec) and n = 4 (mRec) independent titrations.

|  | **N** | **K<sub>D</sub> (µM)** | **ΔH<br>(kJ/mol)** | **-TΔS<br>(kJ/mol)** | **ΔG<br>(kJ/mol)** |
|---|---|---|---|---|---|
| **nmRec** | 1.83 ± 0.10 | 8.12 ± 0.88 | -41.23 ± 3.43 | +12.10 ± 3.14 | -29.10 ± 0.26 |
| **mRec** | 1.39 ± 0.24 | 1.41 ± 0.62 | -20.57 ± 1.43 | -13.05 ± 2.22 | -33.62 ± 1.13 |

The thermodynamic signatures of the two forms were markedly different. Ca^2+^ binding to nmRec was strongly enthalpy-driven (ΔH = −41.23 ± 3.43 kJ/mol) and opposed by an unfavorable entropic term (−TΔS = +12.10 ± 3.14 kJ/mol). In mRec, the enthalpic contribution was halved (ΔH = −20.57 ± 1.43 kJ/mol) and the entropic term became favorable (−TΔS = −13.05 ± 2.22 kJ/mol). Myristoylation therefore reduced the favorable binding enthalpy by ∼21 kJ/mol while providing a ∼25 kJ/mol entropic gain, resulting in a net ∼4.5 kJ/mol stabilization of the Ca^2+^-bound state. Because ITC reports the overall heat associated with Ca^2+^ coordination and the coupled conformational rearrangement, these parameters describe the combined energetics of both processes.^28^ Moreover, since the mRec preparations used for ITC were ∼75% myristoylated (Section 2.2), the parameters measured for mRec are population-weighted averages, and the thermodynamic differences between the two forms are likely underestimated.

We then monitored the Ca^2+^-induced changes in tertiary structure by near-UV CD spectroscopy (**Fig. 2**). Both forms showed a Ca^2+^-dependent decrease in the magnitude of the negative dichroic bands of aromatic residues, most prominently at 292 nm (Trp region) in nmRec and at 277 nm (Tyr region) in mRec. Fitting of the normalized titration curves yielded comparable half-maximal transition points (EC_50_ = 41.6 ± 9.7 µM for nmRec and 39.3 ± 0.2 µM for mRec; **Table 2**) but different Hill coefficients (n_H_ = 0.74 ± 0.17 and 1.39 ± 0.04, respectively). Since the titrations were performed in the absence of Ca^2+^ buffers and at protein concentrations exceeding the ITC-derived K_D_ values, EC_50_ values refer to the total metal concentration and do not represent intrinsic affinities. They were therefore used as operational descriptors of the ligand-induced conformational transition, allowing internal comparison between different ligands (Ca^2+^ and Cd^2+^) and conditions (absence or presence of the GRK1(1–25) peptide) under identical experimental settings. Within this framework, the similar EC_50_ values indicate that the rearrangement sensed by aromatic residues requires comparable amounts of Ca^2+^ in the two forms, whereas the different n_H_ values point to a myristoylation-dependent change in the shape of the transition, consistent with a more cooperative process in mRec (n_H_ > 1) than in nmRec (n_H_ < 1). Since the transitions occur under near-stoichiometric conditions, these values are apparent and are used here as a qualitative indication; with this caveat, the trend is in line with the cooperativity induced by myristoylation in the bovine ortholog.^1^

**Fig. 2.**
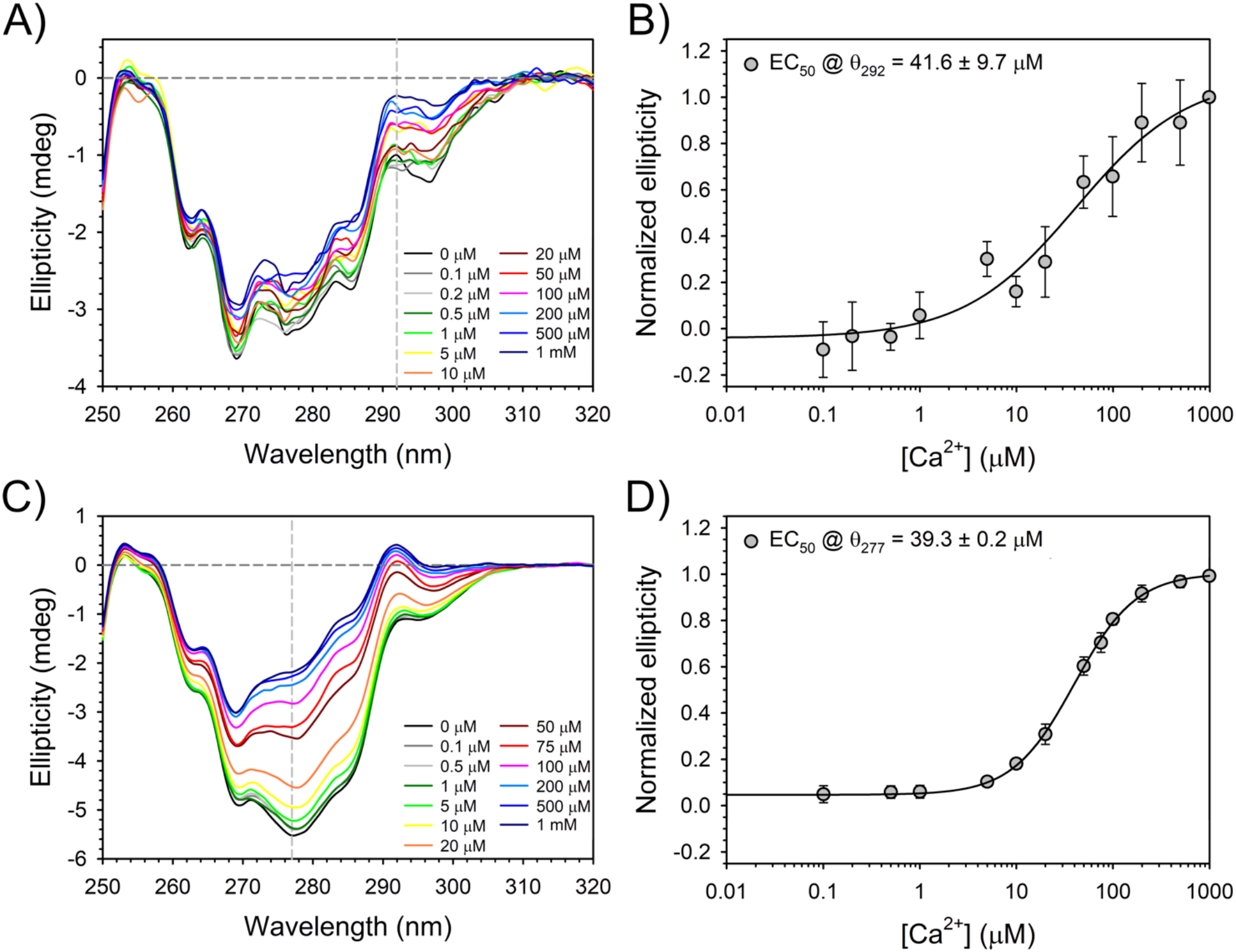
Ca^2+^-induced changes in the tertiary structure of human nmRec and mRec monitored by near-UV CD spectroscopy. (A) Near-UV CD spectra of 30 µM nmRec recorded at increasing total Ca^2+^ concentrations, as indicated. (B) Normalized ellipticity at 292 nm as a function of total [Ca^2+^], fitted to a four-parameter Hill equation. (C) Near-UV CD spectra of 25 µM mRec recorded at increasing total Ca^2+^ concentrations. (D) Normalized ellipticity at 277 nm as a function of total [Ca^2+^], fitted to a four-parameter Hill equation. Data are mean ± SEM of 3 (nmRec) and 6 (mRec) independent titrations. EC_50_ and n_H_ values are reported in Table 2.

**Table 2.**
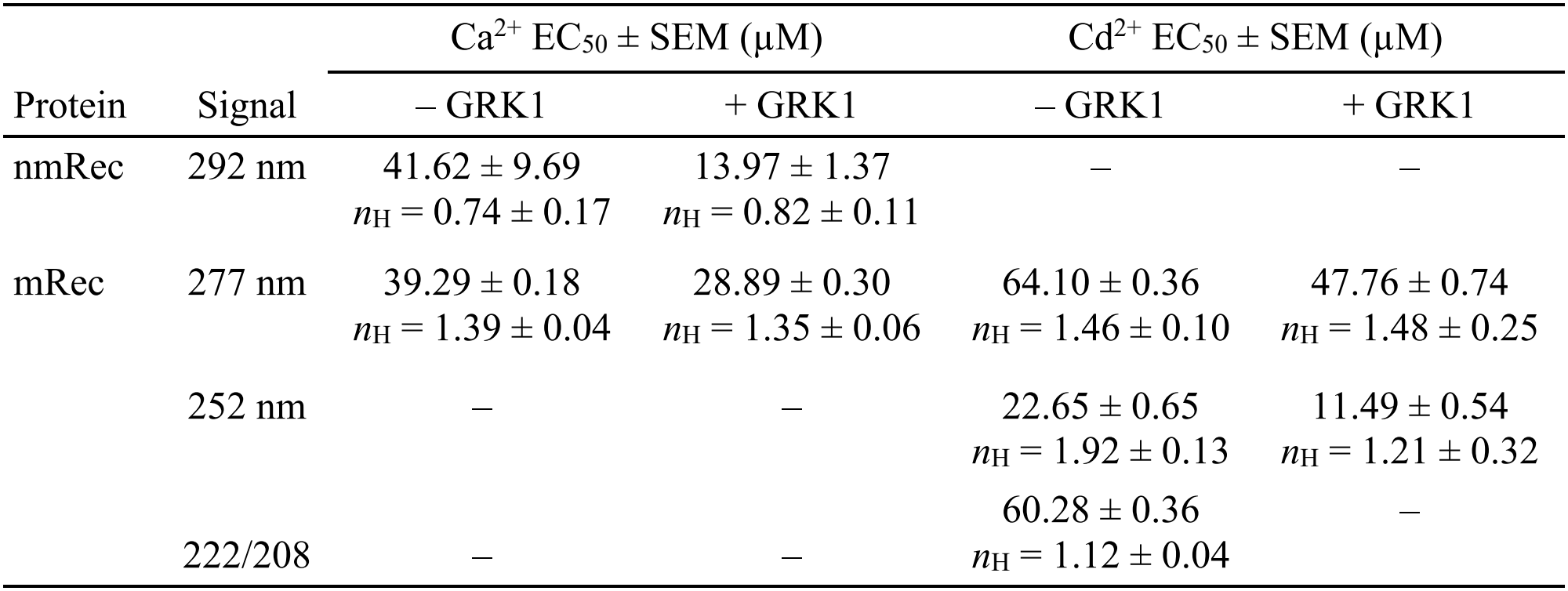
Summary of Ca^2+^- and Cd^2+^-induced conformational transitions of human nmRec and mRec estimated by CD spectroscopy. EC_50_ and *n*_H_ values were obtained by fitting CD titrations to a four-parameter Hill equation and refer to the total metal concentration; they are intended for comparison between ligands and conditions within this study and do not represent intrinsic binding affinities (Section 2.5). Near-UV titrations were monitored at the indicated wavelengths on 25–30 µM protein, in the absence or presence of the GRK1(1–25) peptide (1.5-fold molar excess). The far-UV Cd^2+^ titration was monitored as the θ_222_/θ_208_ ratio on 9 µM protein and is not directly comparable with near-UV values. EC_50_ values are mean ± SEM of 3–6 independent titrations.

|  |  | Ca<sup>2+</sup> EC<sub>50</sub> ± SEM (µM) |  | Cd<sup>2+</sup> EC<sub>50</sub> ± SEM (µM) |  |
| Protein | Signal | – GRK1 | + GRK1 | – GRK1 | + GRK1 |
|---|---|---|---|---|---|
| nmRec | 292 nm | 41.62 ± 9.69<br>*n*<sub>H</sub> = 0.74 ± 0.17 | 13.97 ± 1.37<br>*n*<sub>H</sub> = 0.82 ± 0.11 | – | – |
| mRec | 277 nm | 39.29 ± 0.18<br>*n*<sub>H</sub> = 1.39 ± 0.04 | 28.89 ± 0.30<br>*n*<sub>H</sub> = 1.35 ± 0.06 | 64.10 ± 0.36<br>*n*<sub>H</sub> = 1.46 ± 0.10 | 47.76 ± 0.74<br>*n*<sub>H</sub> = 1.48 ± 0.25 |
|  | 252 nm | – | – | 22.65 ± 0.65<br>*n*<sub>H</sub> = 1.92 ± 0.13 | 11.49 ± 0.54<br>*n*<sub>H</sub> = 1.21 ± 0.32 |
|  | 222/208 | – | – | 60.28 ± 0.36<br>*n*<sub>H</sub> = 1.12 ± 0.04 | – |

### 3.2. NMR reveals sequential EF-3/EF-2 occupancy and a myristoyl-dependent rearrangement of the apo state

To resolve Ca^2+^ binding at the residue level, we characterized ^15^N- and ^13^C/^15^N-labeled nmRec and mRec by solution NMR spectroscopy (**Fig. S2**). The ^1^H-^15^N HSQC spectrum of apo nmRec displayed well-dispersed resonances, indicative of a folded protein, but about one third of the expected amide signals (70 out of 192) were missing. The missing signals clustered at the N-terminus, in the 68–111 stretch encompassing the EF-2 loop and the inter-domain linker, and at the C-terminus, pointing to conformational exchange and/or enhanced solvent exchange in the Ca^2+^-free non-myristoylated protein. Stepwise addition of Ca^2+^ progressively sharpened the resonances and allowed the backbone assignment of the Ca^2+^-bound species. At sub-stoichiometric Ca^2+^, a second set of signals appeared for residues of the EF-3 loop, in slow exchange with those of the apo form, whereas EF-2 residues remained unperturbed (**Fig.3A**). This intermediate species, with Ca^2+^ bound to EF-3 only (hereafter E-Ca nmRec, E stands for empty site), could be fully populated and ∼80% of its backbone resonances were assigned (BMRB access number 54048). Further addition of Ca^2+^ led to occupancy of EF-2, with EF-2 amide resonances in the fast-to-intermediate exchange regime (**Fig. 3B,C and Fig S2B**), yielding the fully loaded form (Ca-Ca nmRec; 87.7% of backbone resonances assigned) (BMRB access number 54047). **Fig. 3C** shows the NMR signals of apo T80 in fast exchange with the metallated form, for this residue the amide signal of apo nmRec is broaden beyond detection while it appears upon addition of increasing amount of Ca^2+^ demonstrating that some residues located in EF-2 binding loop are still affected by conformational equilibria even if the EF-3 binding site is loaded with metal ion.

**Fig. 3.**
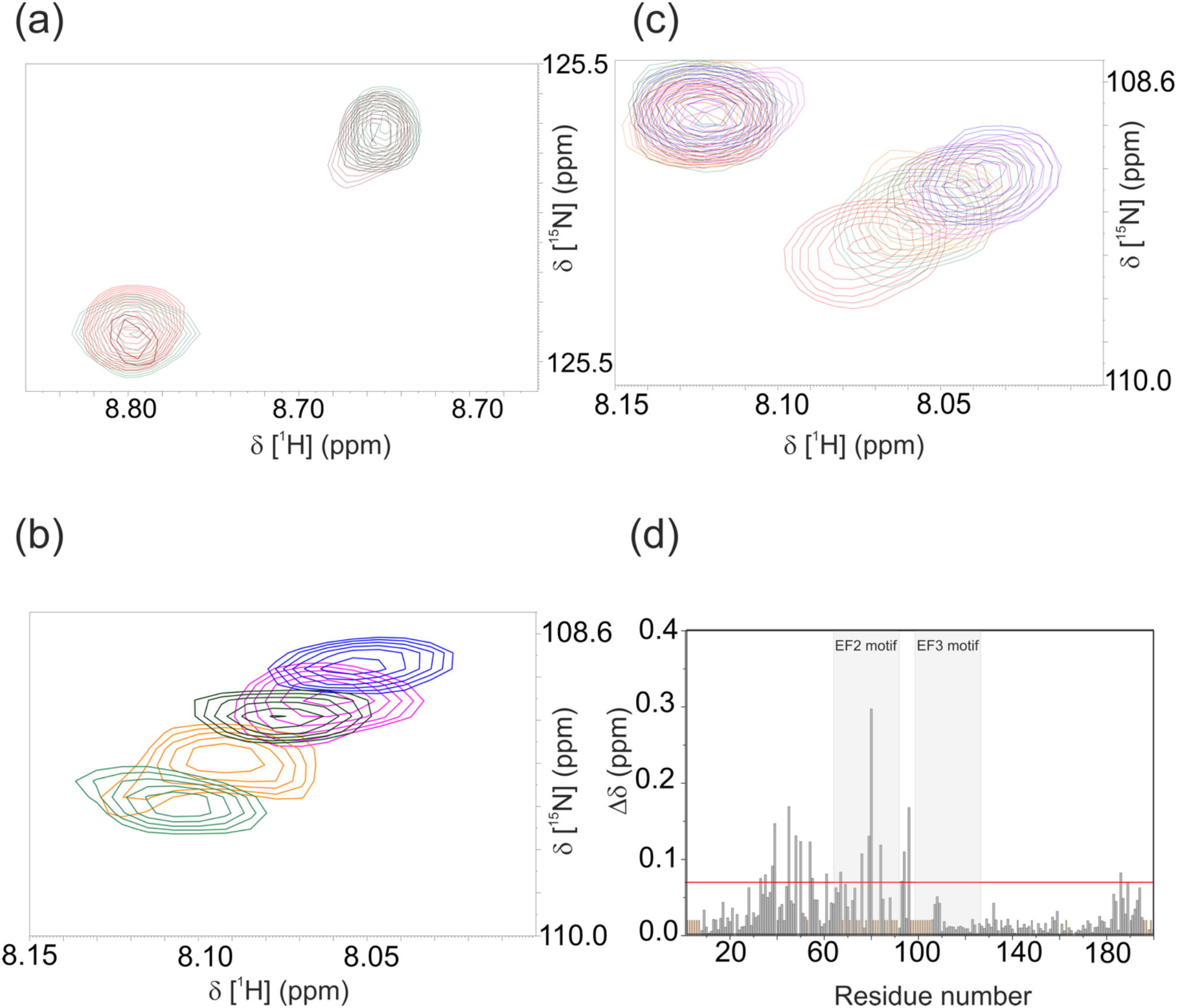
Residue-level characterization of Ca^2+^ binding by solution NMR. (A) NMR titration of apo nmRec with Ca^2+^. ^1^H-^15^N HSQC signals of residue K119 located in EF-3 site. The Ca^2+^:nmRec ratio was 0 (black), 0.2 (brown), 0.7 (green), 2 (red). (B,C) NMR titration of E-Ca nmRec with Ca^2+^. ^1^H-^15^N HSQC signals of residue K194 in B and T80 in C. The Ca^2+^:nmRec ratio was 0 (red), 0.1 (green), 0.6 (orange), 1.6 (brown), 2 (pink), 4,5 (blue). nmRec concentration was 90 µM in both titrations. (D) Combined ^1^H-^15^N chemical shift differences (Δδ) between E-Ca nmRec and Ca-Ca nmRec as a function of residue. The average values plus a standard deviation is shown as red line. Proline residues and residues for which the assignments are missed in one the two forms are shown as orange bars.

Two-dimensional lineshape analysis of the EF-2 titration yielded K_D_ = 17.4 ± 1.8 µM. The slow-exchange behavior of EF-3 and its occupancy at sub-stoichiometric Ca^2+^ are consistent with a considerably higher affinity for this site, which thus acts as the high-affinity site, as in the bovine ortholog.^1^ The sequential and independent occupancy of the two sites, with markedly different affinities, provides a structural rationale for the non-cooperative Ca^2+^-induced transition observed for nmRec by near-UV CD (n_H_ < 1; Section 3.1). In order to estimate the K_D_ value for the EF-3 binding site of nmRec a competition assay was performed as described in material method. An apparent K_D_ of 1.2 ± 0.5 µM was calculated for EF-3 binding site.

Secondary structure prediction from the backbone chemical shifts of Ca-Ca nmRec identified eleven α-helices and four short β-strands, consistent with the fold of bovine recoverin; eight helices form the four EF-hand motifs (**Fig. S3A**). Comparison of the chemical shifts of E-Ca and Ca-Ca nmRec showed that Ca^2+^ binding to EF-2 perturbs residues located within the EF-2 motif, in the preceding EF-1 region (residues 35–60), in the loop between EF-2 and EF-3, and some residues located at the C-terminal, whereas the rest of the protein was essentially unaffected (**Fig. 3D**). Occupancy of EF-2 thus induces a local rearrangement of the N-terminal domain without altering the overall fold established upon Ca^2+^ binding to EF-3.

The ^1^H-^15^N HSQC spectrum of apo mRec was markedly different from that of apo nmRec **Fig. S4A**. A larger number of well-dispersed resonances was observed, and 89.9% of the backbone amides could be assigned, with unassigned residues confined mainly to the EF-2 loop (H68–F70, F73, N76–D78) (BMRB access number 54043). The secondary structure of apo mRec closely resembled that of the Ca^2+^-bound non-myristoylated protein (**Fig. S3B**). Nevertheless, the chemical shifts of the two apo forms differed extensively along the sequence, with the largest perturbations (Δδ > 1 ppm) in the N-terminal region (residues 8–20) and around residue 44, and significant differences extending to both EF-hand domains (**Fig. S4B**). These differences cannot be explained by a local effect of the acyl chain alone. Rather, they indicate that sequestration of the myristoyl group reorganizes the apo state as a whole, locking the N-terminal helices into a compact conformation, in agreement with the structure of Ca^2+^-free bovine mRec, in which the myristoyl group is buried in a hydrophobic pocket formed by five flanking helices.^3^ Conversely, the N-terminal region of apo nmRec underwent only minor chemical shift changes upon Ca^2+^ binding (**Fig. S4C,D**), suggesting that, without the myristoyl group, the N-terminal helices already sample a conformation close to that of the Ca^2+^-bound state. This would account for the higher conformational heterogeneity of apo nmRec and for the larger enthalpic contribution to Ca^2+^ binding measured by ITC for this form (**Table 1**).

^15^N relaxation measurements (R_1_, R_2_ and {^1^H}-^15^N NOE) showed that E-Ca nmRec, Ca-Ca nmRec and apo mRec share a rigid backbone, with fast (ps–ns) motions confined to the C-terminal segment and conformational exchange (µs–ms) contributions to R_2_ for residues flanking the EF-2 motif (**Fig. S5**). In E-Ca nmRec, exchange broadening also affected the 94–97 loop connecting EF-2 and EF-3, which became restrained once both sites were occupied with exception of T93. The rotational correlation times estimated for the three forms were virtually identical (τ_c_ = 10.3 ± 1.2 ns for E-Ca nmRec, 9.9 ± 1.0 ns for Ca-Ca nmRec and 9.8 ± 1.0 ns for apo mRec), in line with the values predicted by HYDRONMR on the bovine mRec (PDB:1LA3:11.3 ns) or human nmRec (PDB: 2D8N:11.2 ns). This indicates that, under NMR conditions, all these forms are monomeric, and that the spectral differences described above reflect conformational rather than oligomeric changes.

Titration of apo mRec with Ca^2+^ initially perturbed the EF-3 resonances, which shifted to positions superimposable on those of Ca^2+^-bound nmRec. This indicates that EF-3 is also the first site to be occupied in the myristoylated protein, and that myristoylation does not affect the local structure of the Ca^2+^-bound EF-3 site. At higher Ca^2+^ concentrations, however, most amide signals broadened beyond detection (**Fig. S6A**), consistent with protein self-association triggered by the Ca^2+^-dependent extrusion of the myristoyl group at the sub-millimolar protein concentrations required for NMR. Addition of n-octyl-β-D-glucopyranoside (25 mM) restored a large fraction of the signals (**Fig. S6B**). The heteronuclear mobility data (**Fig. S6C**) show that residues located in the first helix (stretch 7-11) experience internal motions on the ns-ps timescale, while the close conformation adopted by the apo mRec, causes rigidity of this region. Moreover, residues located within EF-1 loop region are affected by conformational exchange dynamic, confirming the high degree of conformational plasticity of Ca-Ca mRec. Finally, the overall increase of τ_c_ to 12.5 ns under these conditions is compatible with transient association of Ca^2+^-loaded mRec with detergent micelles. In contrast, DLS measurements at 21–36 µM protein showed that Ca^2+^-bound mRec remains in a predominantly monomeric state (**Table S4**), indicating that the self-association observed by NMR is concentration-dependent.

### 3.3. Cd^2+^ triggers a Ca^2+^-like conformational change in myristoylated recoverin

EF-hand motifs can accommodate divalent cations other than Ca^2+^ and Mg^2+^. In bovine recoverin, Cd^2+^ coordinates the conserved glutamate at position 12 of the EF-hand loops in a bidentate fashion and, like Ca^2+^, promotes the Ca^2+^-myristoyl switch and membrane association.^14^ We therefore investigated the structural consequences of Cd^2+^ binding to the physiologically relevant myristoylated form of human recoverin, using Ca^2+^ as a reference (**Fig. 4**).

**Fig. 4.**
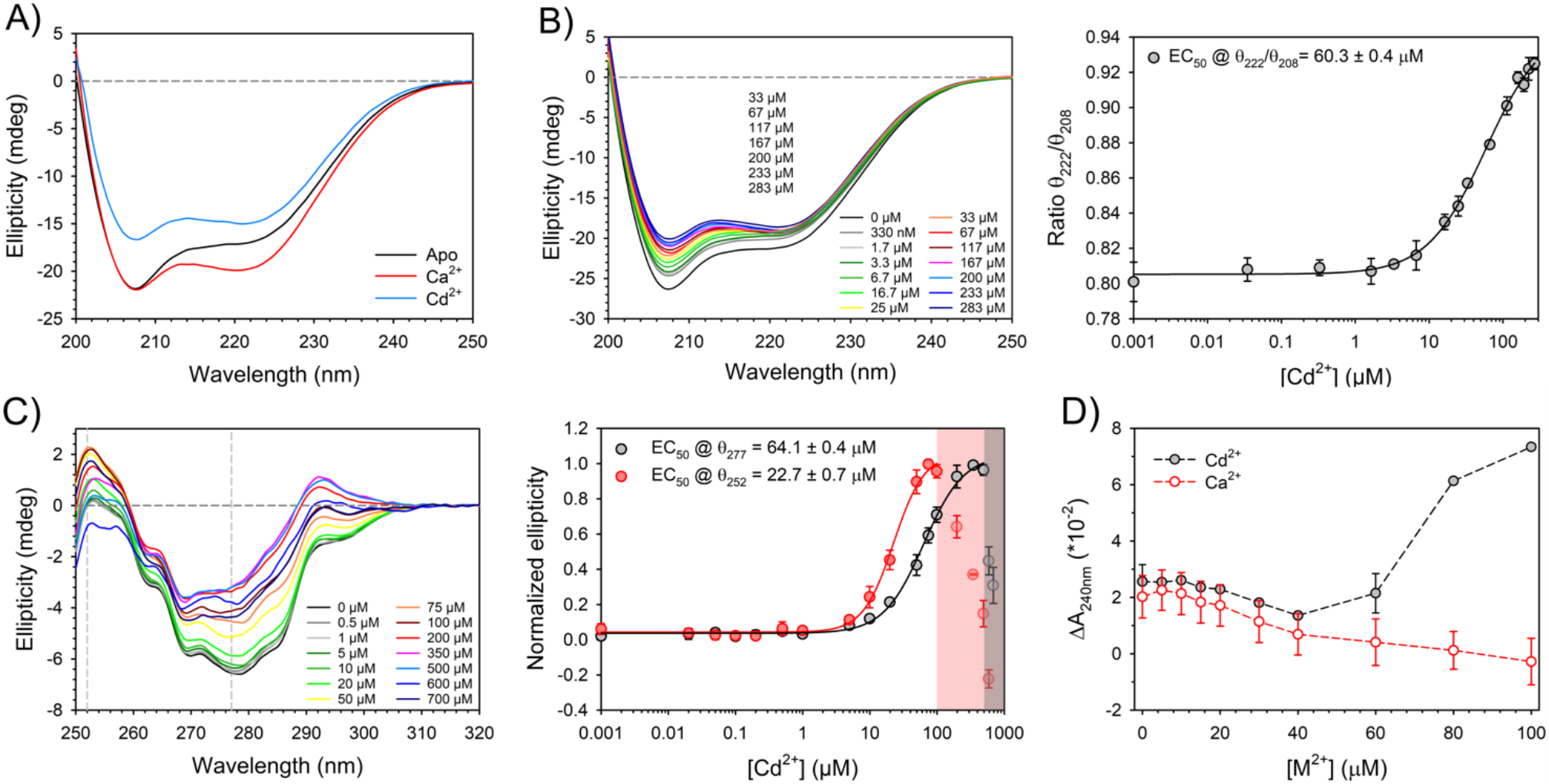
Effect of Ca^2+^ and Cd^2+^ on the secondary and tertiary structure of human mRec. (A) Far-UV CD spectra of 9 µM mRec in the absence of ions (Apo, black) and in the presence of 200 µM Ca^2+^ (red) or Cd^2+^ (blue). (B) Left: far-UV CD spectra of mRec at increasing Cd^2+^ concentrations (0– 283 µM). Right: θ_222_/θ_208_ ratio as a function of total [Cd^2+^], fitted to a four-parameter Hill equation. (C) Left: near-UV CD spectra of 25 µM mRec at increasing Cd^2+^ concentrations (0–700 µM). Right: normalized ellipticity at 277 nm (grey) and 252 nm (blue) as a function of total [Cd^2+^], each fitted to a four-parameter Hill equation. Data points above 350 µM (252 nm, red shaded area) and 500 µM (277 nm, gray shaded area) were excluded from the fits due to protein aggregation. Data are mean ± SEM of 3 independent titrations. EC_50_ and n_H_ values are reported in Table 2. (D) Variations in absorbance (ΔA) at 240 nm of 12.6 µM mRec upon stepwise (0–100 µM) addition of Cd^2+^ (black) or Ca^2+^ (red) corrected for dilution and for the contributions of the protein and of the metal in buffer and normalized to the 320–350 nm region. Data are mean ± SEM of 3 independent titrations.

The far-UV CD spectrum of apo mRec displayed the two minima at 208 and 222 nm typical of α-helical proteins. Ca^2+^ binding increased the relative intensity of the 222 nm band, raising the θ_222_/θ_208_ ratio from 0.78 to 0.90 (**Fig. 4A**), in line with previous observations on bovine mRec.^11^ Saturating Cd^2+^ produced a comparable change in spectral shape (θ_222_/θ_208_ = 0.89; **Fig. 4B**), indicating that the two cations induce a similar rearrangement of the secondary structure. When followed as a function of Cd^2+^ concentration, the change in θ_222_/θ_208_ yielded EC_50_ = 60.3 ± 0.4 µM and n_H_ = 1.12 ± 0.04 (**Fig. 4B**; **Table 2**). During the titration, the overall ellipticity progressively decreased upon each Cd^2+^ addition. This behavior was not observed in single spectra recorded at comparable metal:protein ratios, suggesting a slow, time-dependent loss of soluble protein during the prolonged incubation required for titrations.

In the near-UV region, Cd^2+^ titrations of mRec revealed two distinct transitions (**Fig. 4C**). The signal at 277 nm, in the Tyr region, changed with EC_50_ = 64.1 ± 0.4 µM and n_H_ = 1.46 ± 0.10. Compared with the Ca^2+^-induced transition monitored at the same wavelength under identical conditions (EC_50_ = 39.3 ± 0.2 µM, n_H_ = 1.39 ± 0.04; Section 3.1), Cd^2+^ required a ∼1.6-fold higher metal concentration to elicit the same tertiary structure rearrangement, with similar apparent cooperativity. In contrast, the signal at 252 nm, in the Phe region, responded at substoichiometric metal-to-protein ratios (EC_50_ = 22.7 ± 0.7 µM, n_H_ = 1.92 ± 0.13), indicating that the aromatic clusters reported by the two spectral regions sense distinct steps of the Cd^2+^-induced rearrangement. At high Cd^2+^ concentrations (above 350 µM at 252 nm and 500 µM at 277 nm), both signals deviated from saturation owing to visible protein aggregation, and these points were excluded from the fits. It is worth noting that the residual change at 252 nm in this high-concentration regime does not necessarily report on Phe environments alone,^29^ as contributions from a different oxidation state of Cys residues^30^ and/or from Cys-S^-^ → Cd^2+^ charge-transfer transitions arising from direct thiolate-Cd^2+^ coordination^31^ cannot be excluded.

The spectral changes described above report on the environment of aromatic side chains and do not identify the coordinating ligands. To test whether Cd^2+^ also engages thiol groups, which would not be unambiguously identified by the Ca²⁺-driven conformational response, we recorded UV difference spectra of mRec upon stepwise addition of Cd^2+^ (**Fig. 4D**). Thiolate-to-Cd^2+^ charge transfer transitions give rise to a characteristic positive absorption band around 240 nm, which is diagnostic of Cd–S coordination and is not observed when the same protein is titrated with Ca^2+^ or Zn^2+^.^19, 32^ Titration of 12.6 µM mRec with Cd^2+^ produced a positive band in this region, whereas no such feature developed upon addition of Ca^2+^ over the same concentration range, establishing that the band reports on a Cd^2+^-specific interaction. Notably, the band did not develop progressively from the first additions: it remained undetectable up to ∼4 Cd^2+^ equivalents per protein and appeared between 40 and 50 µM Cd^2+^. Using a molar absorptivity of ∼5,500–6,000 M^−1^ cm^−1^ per thiolate–Cd^2+^ bond,^19^ the amplitude reached at the highest metal concentration corresponds to approximately one Cd–S bond per protein molecule.^19^ Cd^2+^ therefore coordinates a cysteine thiol of human recoverin, but only once the metal exceeds the stoichiometry of the EF-hand sites, identifying this interaction as a secondary, low-affinity event and not as the origin of the substoichiometric transition detected at 252 nm.

To assess whether mRec loaded with one cation remains responsive to the other, far- and near-UV CD, intrinsic Trp and ANS fluorescence spectra were recorded after sequential addition of saturating Ca^2+^ and Cd^2+^ in either order (**Fig. S7**). In the far-UV, the Ca^2+^- and Cd^2+^-bound forms displayed nearly identical θ_222_/θ_208_ ratios (0.90 and 0.89), which converged to 0.91 upon addition of the second cation regardless of the order. A decrease in overall intensity was observed only when Cd^2+^ was added to Ca^2+^-bound mRec. In the near-UV, all metal-bound states differed markedly from the apo form and were similar to one another; the spectra obtained in the presence of both ions closely resembled that of the Cd^2+^-bound form, independently of the order of addition.

Intrinsic Trp fluorescence showed that while either cation moderately quenched the emission of apo mRec, a 5-nm red shift was detectable only upon Ca^2+^-binding (**Table S3**). Nevertheless, both Ca^2+^- and Cd^2+^-bound mRec exhibited spectral variations upon exposure to the other ion, suggesting that mRec is still responsive to the second cation. ANS fluorescence emission, which reports on solvent-exposed hydrophobic surfaces, increased markedly upon Ca^2+^-binding and to a lesser extent upon Cd^2+^-binding. Moreover, ion binding to mRec resulted in a blue shift in the wavelength of maximal fluorescence emission, which was again more pronounced for Ca^2+^-binding (ΔANS λ_em_^max^ = 11 nm, **Table S3**) compared to Cd^2+^-binding (ΔANS λ_em_^max^ = 7 nm). Addition of Ca^2+^ to Cd^2+^-bound mRec increased ANS emission to the level of the Ca^2+^-bound form, whereas addition of Cd^2+^ to Ca^2+^-bound mRec produced a further, smaller increase. Finally, addition of EGTA to ion-loaded mRec almost completely restored the spectrum of the apo form, indicating that the effects of both cations are largely reversible (**Fig. S7**).

Overall, these data show that Cd^2+^ can substitute for Ca^2+^ in triggering the secondary and tertiary structure rearrangement of mRec, although it requires higher concentrations, promotes a smaller exposure of hydrophobic surface and elicits an additional, highly sensitive spectroscopic response not observed with Ca^2+^. The two cations can bind simultaneously, and in their co-presence the hydrophobic surface exposure of mRec is dominated by the Ca^2+^-induced state.

### 3.4. Ca^2+^ and Cd^2+^ exert opposite effects on thermal stability, and Cd^2+^ promotes aggregation

The effects of myristoylation and metal binding on the thermal stability of human recoverin were assessed by following the far-UV CD signal at 208 nm between 20 and 96 °C (**Fig. 5**; **Table S3**). In the apo state, nmRec and mRec showed similar melting temperatures (T_m_ = 68.01 ± 0.04 °C and 69.91 ± 0.06 °C, respectively), with a slightly lower stability of the non-myristoylated form (ΔT_m_ ≈ −1.9 °C). Given the high reproducibility of CD-derived T_m_ values for EF-hand Ca^2+^ sensors (pooled standard deviation below 1 °C across replicates),^33^ this difference is likely to be significant and is consistent with the more compact apo state of mRec detected by NMR (Section 3.2). Ca^2+^ binding stabilized both forms, but to a markedly different extent: the T_m_ increased by ∼17 °C in nmRec (85.06 ± 0.17 °C) and by ∼8 °C in mRec (77.74 ± 0.10 °C). Myristoylation thus attenuates the Ca^2+^-induced stabilization, in line with the requirement for the Ca^2+^-bound mRec to extrude the acyl chain from its hydrophobic pocket.

**Fig. 5.**
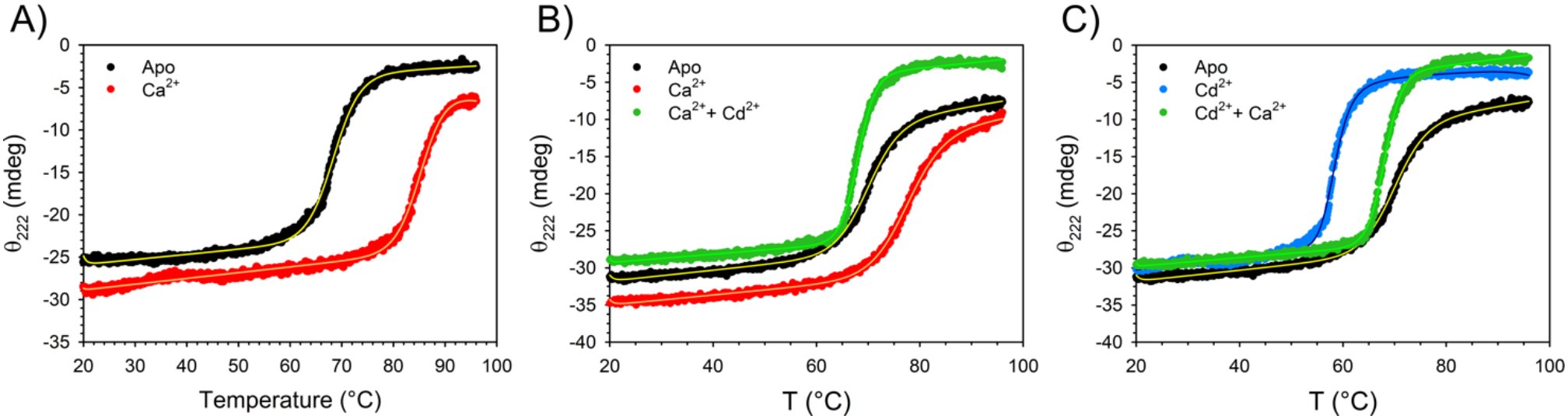
Thermal stability of human nmRec and mRec in different metal-bound states. Thermal denaturation profiles (20 – 96 °C) of 7–10 µM Rec, monitored by the ellipticity at 208 nm. (A) nmRec in the absence of ions (Apo, 500 µM EGTA, black) and in the presence of 100 µM Ca^2+^ (red). (B) mRec in the absence of ions (Apo, 500 µM EGTA, black), in the presence of 100 µM Ca^2+^ (red), and after addition of 100 µM Cd^2+^ (green). (C) mRec in the absence of ions (Apo, 500 µM EGTA, black), in the presence of 100 µM Cd^2+^ (blue), and after addition of 100 µM Ca^2+^ (green). Solid lines represent the best fits to a two-state unfolding model with linear baselines (Section 2.7). T_m_ values are reported in Table S3.

In contrast to Ca^2+^, Cd^2+^ markedly destabilized mRec, lowering its T_m_ by ∼11.6 °C to 58.35 ± 0.10 °C (**Fig. 5C**). When both cations were present at equal concentrations, an intermediate T_m_ was obtained (67.94 ± 0.03 °C and 68.06 ± 0.03 °C for the apo→Ca^2+^→Cd^2+^ and apo→Cd^2+^→Ca^2+^ sequences, respectively), independently of the order of addition and nearly coinciding with the mean of the values measured for the Ca^2+^- and Cd^2+^-bound forms. Therefore, although Cd^2+^ reproduces the Ca^2+^-induced conformational change at room temperature (Section 3.3), it does not confer the corresponding thermodynamic stabilization, and its destabilizing effect prevails over the stabilization provided by Ca^2+^ when both ions are bound.

To assess whether Cd^2+^ affects the oligomeric state of mRec, we performed DLS measurements on apo and Ca^2+^-bound mRec upon stepwise addition of Cd^2+^ (**Fig. S8**; **Table S4**). In the absence of Cd^2+^, apo and Ca^2+^-bound mRec displayed hydrodynamic diameters of 6.16 ± 0.57 nm and 6.94 ± 0.44 nm, respectively, with stable mean count rates (MCR) over the time of measurement, indicating the absence of aggregation. Addition of Cd^2+^ at 1:1 and 1:2 mRec:Cd^2+^ molar ratios increased the hydrodynamic diameter of apo mRec to 8.97 ± 0.23 and 9.52 ± 0.30 respectively, and of the Ca^2+^-bound form to 10.05 ± 0.45 and 10.01 ± 0.44, respectively. Concurrently, both apo and Ca^2+^-bound mRec showed an increase in MCR upon Cd^2+^ exposure, with the former being more affected than the latter (∼4-fold vs ∼2-fold increase), suggesting the formation of small oligomers. At a 1:6 ratio, large aggregates (∼250–550 nm) were detected for both apo and Ca^2+^-bound mRec, together with a steep increase in MCR to ∼3000 kcps. Subsequent addition of excess EGTA restored a hydrodynamic diameter of 6.39 ± 1.9 nm and 7.16 ± 1.99 nm in the samples with no Ca^2+^ and with Rec:Ca^2+^ molar ratio 1:20, respectively, thus compatible with monomeric mRec. However, under both conditions the MCR dropped >2.5-fold compared to that of the starting sample. Interestingly, upon ion chelation the area under the peak of the monomeric protein was almost halved compared the sample prior to Cd^2+^ exposure in the absence of Ca^2+^ (82.7 ± 5.1 % vs 40.5 ± 29.7 %), while cation chelation of Ca^2+^-exposed mRec resulted in a slight increase in peak area (78.0 ± 3.2 % vs 86.1 ± 13.2 %), suggesting improved disaggregation. This might indicate that metal removal disassembles the soluble oligomers although without complete recovery of the aggregated protein, and that this process is more efficient when residual Ca^2+^ is present, suggesting that Cd^2+^-induced aggregation is only partially reversible and Ca^2+^-dependent.

Taken together, these data indicate that Cd^2+^ binding lowers the thermal stability of mRec and, at metal:protein ratios above 1:2, promotes its self-association into large aggregates, consistent with the deviations from saturation observed at high Cd^2+^ concentrations in the CD titrations (Section 3.3).

### 3.5. NMR mapping of Cd^2+^ binding to human recoverin

To identify the Cd^2+^-binding sites at the residue level, ^15^N-labeled apo nmRec was titrated with Cd^2+^ up to a 1:4 protein:metal ratio and monitored by ^1^H-^15^N HSQC spectroscopy (**Fig. 6A**). Cd^2+^ addition caused significant chemical shift perturbations for residues of the EF-3 Ca^2+^-binding loop, with the appearance of separate resonances and progressive line broadening, indicating binding in the intermediate-to-slow exchange regime on the NMR timescale (**Fig. 6A**, inset). The ^1^H-^15^N HSQC spectrum of the Cd^2+^-bound species was closely similar to that of Ca^2+^-loaded nmRec, with only minor chemical shift differences in the EF-3 region, indicating that Cd^2+^ occupies EF-3 and induces a local conformation similar to that elicited by Ca^2+^. This observation agrees with the Ca^2+^-like, bidentate coordination of Cd^2+^ by EF-hand glutamates reported for bovine recoverin^14^ and with the Ca^2+^-like secondary and tertiary structure changes observed by CD (Section 3.3). At 1:4 protein:metal ratio residues of the EF-2 site are not affected by Cd^2+^. Moreover, increasing the metal:protein ratio led to generalized line broadening and eventually to sample precipitation before EF-2 saturation could be reached, confirming that in these experimental conditions Cd^2+^ promotes protein aggregation due to non-specific interactions which become significant at high metal concentrations.

**Fig. 6.**
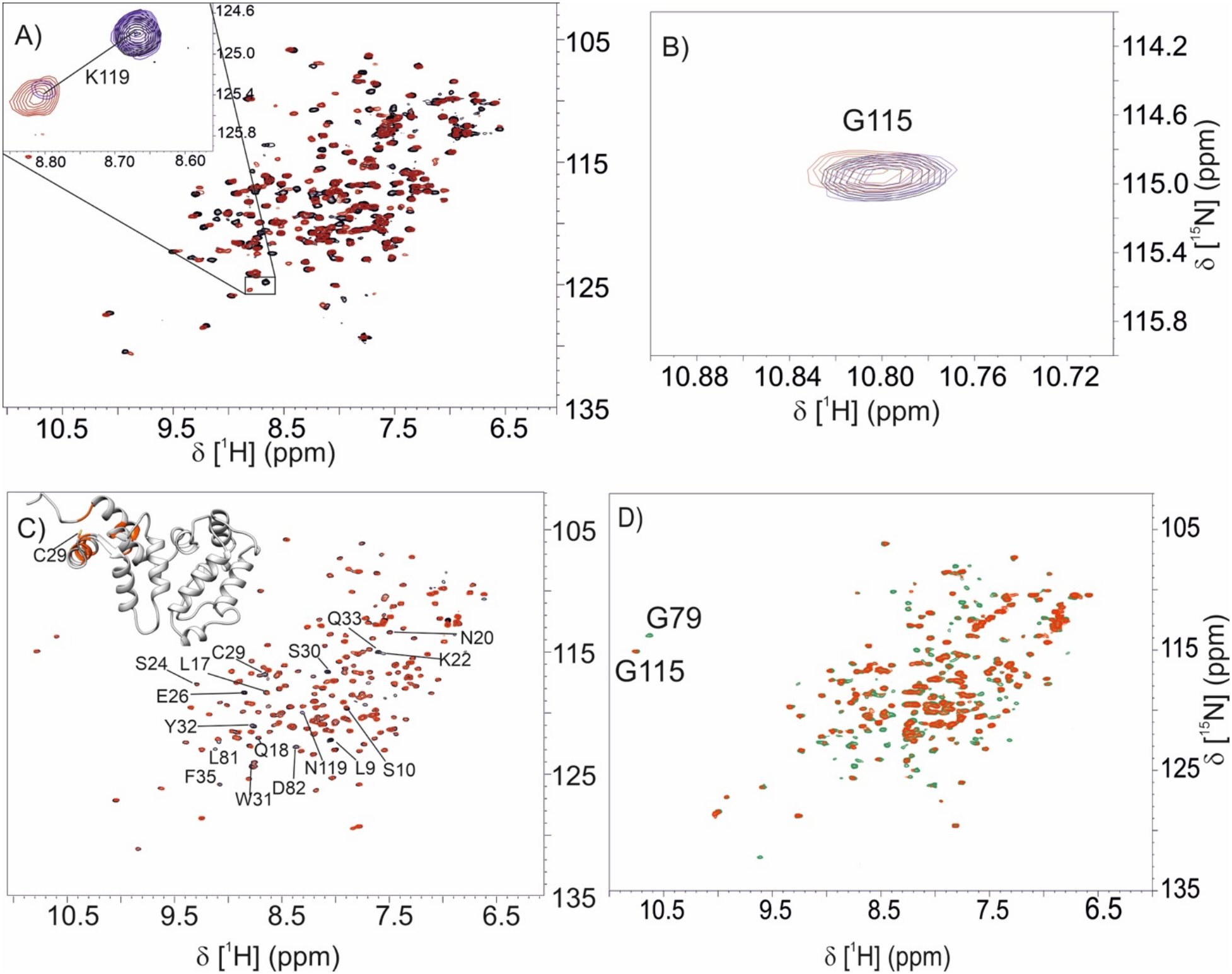
NMR characterization of Cd^2+^ binding to human recoverin. (A) Overlay of ¹H-¹⁵N HSQC spectra of apo nmRec in the absence (black) and presence of 4 equivalents of Cd²⁺ (red). Inset: amide resonance of K119, located in the EF-3 loop, for apo nmRec (black) and in presence of 2 (blue) and 4 (red) equivalents of Cd²⁺. (B) Overlay of ¹H-¹⁵N HSQC spectra of E-Ca nmRec in the presence of increasing amount of Cd²⁺. Residues G79 (EF-2) and G115 (EF-3) are shown. Their chemical shifts remain unperturbated upon addition of Cd²⁺. (C) Overlay of ¹H-¹⁵N HSQC spectra Ca-Ca nmRec (red) and Ca-Ca nmRec (blue) in the presence of >4 equivalents of Cd^2+^. The labelled resonances, including that of C29, broaden beyond detection at higher Cd²⁺ concentrations. Inset: position of C29 in the structure of recoverin [PDB ID 2D8N]. Residues whose amide resonances disappear upon addition of Cd^2+^ are mapped onto the 3D structure in orange. (D) apo mRec in the presence of 25 mM n-octyl-β-D-glucopyranoside titrated with Cd²⁺. 1:4 mRec:Cd^2+^ molar ratio (red) and 1:10 mRec:Cd^2+^ molar ratio (green). The amide resonances of G115 (EF-3) and G79 (EF-2) indicative of the presence of bound cadmium ions are labelled. All the spectra were recorded at 310 K in 20 mM Tris-HCl pH 7.1, 150 mM NaCl, 1 mM DTT.

As the chemical shift of ^113^Cd nuclei is sensitive to the nature, number and geometric arrangement of the coordinating ligands,^34–35^ we exploited it as a fingerprint of the donor atoms. The 1D ^113^Cd NMR spectrum acquired on ^15^N labelled nmRec:Cd^2+^ mixture at a 1:4 protein-to-metal ratio, showed a single resonance at 15.5 ppm (**Figure S9**) whereas the corresponding Cd-containing buffer in the absence of protein displayed a resonance at 73 ppm. The ^1^H-^15^N HSQC recorded on the same sample showed complete disappearance of the apo EF-3 site resonances and appearance of the Cd-bound EF-3 resonances. The ^113^Cd NMR signal resonates at higher chemical shift values with respect to those reported for a Cd^2+^ hepta-coordinated located in a calcium binding site and suggests a lower coordination number and/or a coordination sphere completed with chloride ions.^36–37^ No additional ^113^Cd signals could be detected in these conditions. NMR spectrum was also acquired at higher protein:Cd^2+^ ratio but also in this case no new resonance was observed. The generalized line broadening observed in the ^1^H-^15^N HSQC spectrum at increasing Cd²⁺ concentrations suggest indeed that protein aggregation may occur under these conditions, potentially hampering the detection and characterization of EF-2 metal-binding site. To test whether Cd^2+^ competes with Ca^2+^, equivalent titrations were performed on ^15^N E-Ca and ^15^N Ca-Ca nmRec (**Fig. 6B,C**). In both cases, the resonances of EF-2 and EF-3 remained essentially unchanged, indicating that under these conditions Cd^2+^ does not displace Ca^2+^ from pre-occupied sites. Interestingly, at a Ca-Ca nmRec:Cd^2+^ ratio higher than 1:4, the amide signals of a cluster of N-terminal residues (L9, S10, L17, Q18, N20, K22, S24, E25, E26, C29, S30, W31, Y32, F35, D82) broadened beyond detection, revealing that at high concentrations, Cd^2+^ interacts with the N-terminal region of the protein, outside the canonical EF-hand sites (**Fig. 6C**). Among the affected residues is C29. The metal-to-protein ratio at which this occurs matches that required for the appearance of the thiolate-to-Cd^2+^ charge transfer band detected by UV difference spectroscopy (Section 3.3), so that two independent techniques, applied to the non-myristoylated and myristoylated forms respectively, converge on the same stoichiometry and identify the N-terminal region, and C29 in particular, as the site of the secondary Cd^2+^ interaction.

The binding of Cd^2+^ to apo mRec was studied in the presence of OG following the same procedure applied for Ca^2+^ NMR titrations. In this experimental condition apo mRec, was titrated with increasing amounts of Cd^2+^ up to 1:10 protein to Cd^2+^ ratio. At 1:4 protein:metal ratio the EF-3 was saturated with Cd^2+^ whereas the EF-2 binding site was bound to Cd^2+^ at higher metal ion concentration (**Fig. 6D**). These data demonstrate that both sites of mRec in the presence of OG can bind Cd^2+^ even if with different binding affinities.

### 3.6. The GRK1(1–25) peptide increases metal sensitivity and binds human recoverin with micromolar affinity

The N-terminal region of rhodopsin kinase (GRK1) forms an amphipathic helix that binds the hydrophobic groove exposed by Ca^2+^-loaded recoverin,^6^ and target binding is known to enhance the Ca^2+^ sensitivity of the bovine protein.^11^ We therefore examined how the GRK1(1–25) peptide affects the metal-induced conformational transitions of human recoverin, by repeating the near-UV CD titrations in the presence of a 1.5-fold molar excess of peptide (**Fig. 7**; **Table 2**).

**Fig. 7.**
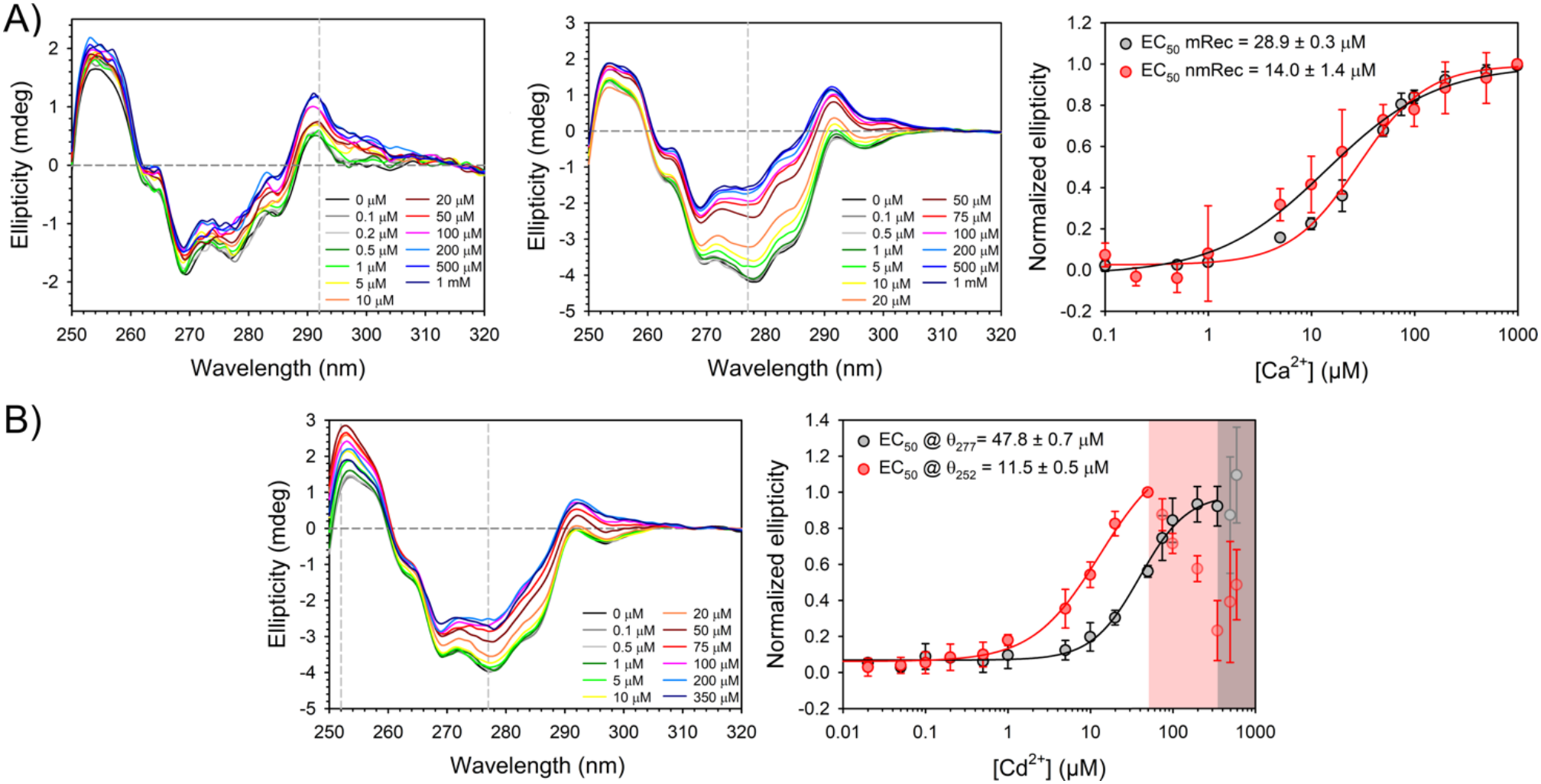
Effect of the GRK1(1–25) peptide on the metal-induced conformational transitions of human recoverin. (A) Left and middle: near-UV CD spectra (250–320 nm) of nmRec and mRec, respectively, recorded at increasing total Ca^2+^ concentrations in the presence of a 1.5-fold molar excess of GRK1(1–25). Right: normalized ellipticity as a function of total [Ca^2+^] (logarithmic scale) for nmRec (292 nm, grey diamonds) and mRec (277 nm, grey circles), each fitted to a four-parameter Hill equation. Data are mean ± SEM of 3 independent titrations. (B) Left: near-UV CD spectra of mRec recorded at increasing total Cd^2+^ concentrations in the presence of a 1.5-fold molar excess of GRK1(1–25). Right: normalized ellipticity at 277 nm (grey) and 252 nm (blue) as a function of total [Cd^2+^], each fitted to a four-parameter Hill equation. Data points above 75 µM (252 nm, red shaded area) and 350 µM (277 nm, gray shaded area), were excluded from the fits due to protein aggregation. Data are mean ± SEM of 4 independent titrations. EC_50_ and n_H_ values are reported in Table 2.

In the presence of GRK1(1–25), the Ca^2+^-induced transition of nmRec, monitored at 292 nm, shifted to lower Ca^2+^ concentrations (EC_50_ = 13.97 ± 1.37 µM vs 41.62 ± 9.69 µM without peptide, a ∼66% reduction), whereas its Hill coefficient remained below unity (n_H_ = 0.82 ± 0.11 vs 0.74 ± 0.17) (**Fig. 7A**). The effect was considerably smaller for mRec: the transition monitored at 277 nm was shifted from 39.29 ± 0.18 µM to 28.89 ± 0.30 µM (∼26% reduction), with unchanged apparent cooperativity (n_H_ = 1.35 ± 0.06 vs 1.39 ± 0.04). Thus, under identical conditions, the peptide increases the Ca^2+^ sensitivity of both forms, but myristoylation markedly attenuates this effect in human recoverin.

The peptide similarly enhanced the sensitivity of mRec to Cd^2+^ (**Fig. 7B**). The transition monitored at 277 nm shifted from 64.10 ± 0.36 µM to 47.76 ± 0.74 µM (∼25% reduction; n_H_ = 1.48 ± 0.25), a relative change comparable to that observed with Ca^2+^ at the same wavelength. In contrast, the high-sensitivity Cd^2+^-dependent event detected at 252 nm was affected about twice as much, with EC_50_ decreasing from 22.65 ± 0.65 µM to 11.49 ± 0.54 µM (∼49% reduction). As in the absence of peptide, deviations from saturation due to protein aggregation were observed at high Cd^2+^ concentrations, occurring at lower metal levels at 252 nm (above 75 µM) than at 277 nm (above 350 µM), possibly suggesting that the peptide promotes Cd^2+^-dependent aggregation, thus these points were excluded from the fit.

Direct binding of the peptide to both Ca-Ca nmRec and Ca-Ca mRec was then assessed by ^1^H-^15^N HSQC titration of ^15^N-labeled nmRec or mRec with GRK1(1–25) (**Fig. 8**). The titration of Ca-Ca mRec with the peptide was performed in the presence of OG. Residues of Ca-Ca nmRec exhibiting large chemical shift variations in the fast-to-intermediate exchange regime, upon addition of increasing amount of GRK1(1-25) were located within the EF-1 and EF-2 motifs as well as in the C-terminal region (**Fig. 8A**). Mapping the interaction region onto the structure of human nmRec (PDBID 2D8N) showed that not only residues belonging to the hydrophobic groove (W31, F35, I52, A64, A66, V69, Y86, I88, A89 and L90), are affected by interaction with GRK1(1-25), but also residues located next to the EF-2 binding site (D74, A75 and T80) and at the C-terminal (F188, E189, K192, V193, K194). TITAN analysis provided a K_D_ = (29 ± 5) µM, indicating a micromolar affinity for the target peptide.

**Fig. 8.**
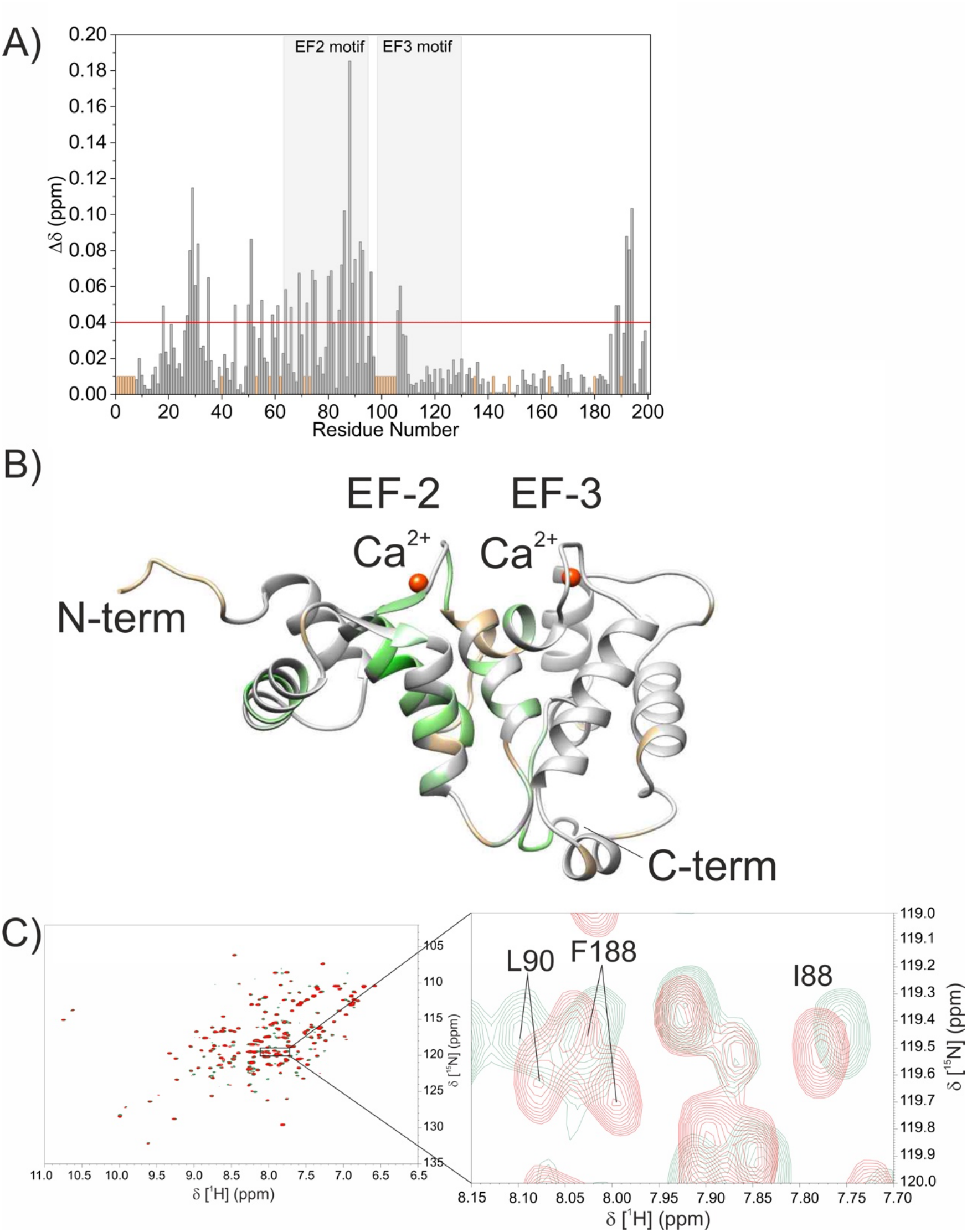
NMR titration of human recoverin with the GRK1(1–25) peptide. (A) Combined ^1^H-^15^N chemical shift differences (Δδ) between Ca-Ca nmRec and Ca-Ca nmRec in complex with GRK1(1-25) as a function of residue. The average values plus a standard deviation is shown as red line. Proline residues and residues for which the assignments are missed in one the two forms are shown as orange bars. (B) Residues whose NMR chemical shifts change during the titration with GRK1(1-25) are colored in grey Δδ ≤ 0.02; in dark grey 0.02 < Δδ ≤ 0.035; light green 0.035 < Δδ ≤ 0.09 and green 0.09 < Δδ ≤ 0.2, respectively, and mapped onto 3D structure of the human recoverin (PDBID 2D8N). (C) NMR titration of Ca-Ca mRec in presence of 25 mM OG (red spectrum) with GRK1(1-25) (green spectrum). All the spectra were recorded at 310 K in 20 mM Tris-HCl pH 7.1, 150 mM NaCl, 1 mM DTT.

NMR titration of Ca-Ca mRec with GRK1(1-25) were also performed, but necessarily in the presence of OG. Largely overlapping set of residues were affected by peptide binding in mRec with respect to nmRec suggesting that GRK1(1-25) interacts in a similar region in both proteins. However, the chemical shift perturbations observed for mRec were substantially smaller (**Fig.8 C**). This is consistent with the interaction of OG with the hydrophobic groove of recoverin, which may compete with GRK1(1-25) binding and thereby reduce the magnitude of the observed chemical shift perturbations. OG was required to maintain the solubility of Ca²⁺-bound mRec under these experimental conditions, but its interaction with the hydrophobic groove limited the quantitative characterization of peptide binding.

Addition of Cd^2+^ to mRec did not abolish the interaction with GRK1(1-25), as small chemical shift changes were still observed upon peptide addition. However, the perturbation remained small in the presence of OG, and the available data did not allow reliable determination of a dissociation constant. Thus, the interaction remained detectable under the conditions tested, but its affinity could not be quantified or directly compared between the Ca²⁺- and Cd²⁺-bound forms.

## 4. Discussion

### 4.1. Species-specific features of Ca^2+^ sensing in human recoverin

Recoverin has been studied almost exclusively in its bovine form, and the extent to which the extensive biophysical knowledge gathered on bRec applies to the human protein has remained unclear. **Table 3** compares the Ca^2+^-binding parameters obtained here for hRec with those reported for bRec using binding-based methods. Parameters describing conformational transitions (EC_50_) are not included, because they were obtained under different experimental designs: here as a function of total metal concentration, to allow the comparison between Ca^2+^ and Cd^2+^ (Section 2.5), and in the previous bovine study as a function of free Ca^2+^ buffered by EGTA.^11^

**Table 3.**
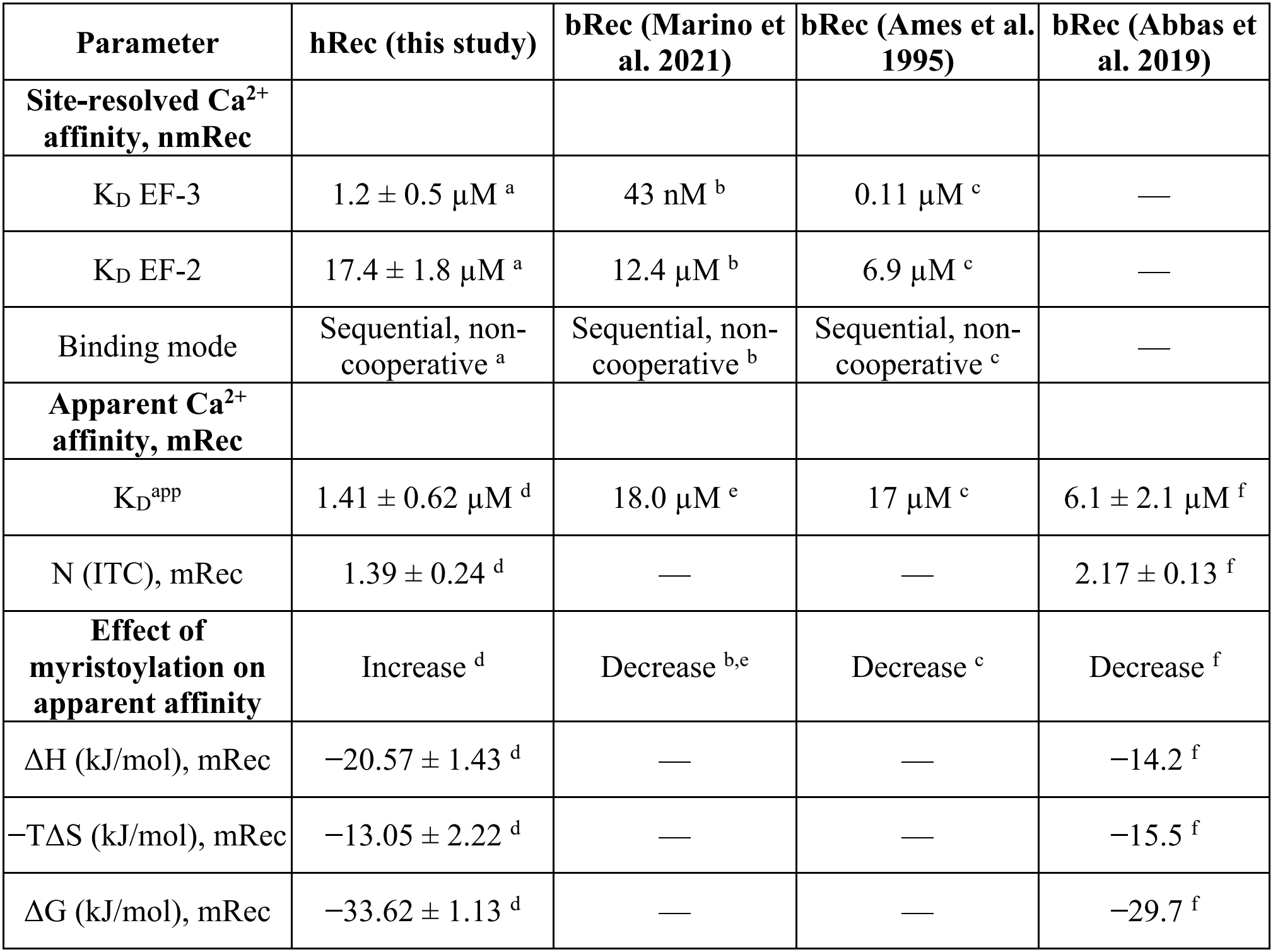
Comparison of Ca^2+^-binding parameters of human and bovine recoverin obtained with binding-based methods. ^a^ ^1^H-^15^N HSQC titration, two-dimensional lineshape analysis, 310 K (this study); ^b^ competition with Br_2_-BAPTA, 25 °C Ref.^11^; ^c^ ^45^Ca^2+^ flow dialysis and spectroscopic methods Ref.^1^; ^d^ ITC, one-set-of-sites model, 25 °C, 5 mM Tris-HCl pH 7.5 (this study); ^e^ competition with Oregon Green BAPTA-5N, 25 °C Ref.^11^; ^f^ ITC, one-set-of-sites model, 25 °C, 5 mM HEPES-KOH pH 7.5, 150 mM KCl Ref.^16^. Values are reported as in the original sources; enthalpic and entropic terms of the bovine dataset were converted from kcal/mol (1 kcal = 4.184 kJ). Because the two ITC datasets were collected in different buffers, enthalpic terms are not strictly comparable when Ca^2+^ binding is coupled to proton exchange. Apparent affinities and cooperativity indices obtained with different methods are not strictly equivalent (see text).

The overall architecture of Ca^2+^ sensing is conserved. In both orthologs, only EF-2 and EF-3 are functional, EF-3 is the high-affinity site occupied first, and binding to the non-myristoylated protein occurs sequentially and without cooperativity.^1, 11^ Our NMR data provide a direct, residue-level confirmation of this hierarchy for hRec, showing that the E-Ca intermediate is fully populated before EF-2 is occupied and that EF-2 binding perturbs the N-terminal domain without affecting the C-terminal EF-3 domain (Section 3.2). The affinity of human EF-2 (17.4 µM) is in the same range as that reported for the bovine site (6.9–12.4 µM).^1, 11^

A notable difference concerns the effect of myristoylation. In bRec, the myristoyl group acts as an allosteric inhibitor that stabilizes the Ca^2+^-free T state, lowering the apparent Ca^2+^ affinity to 17–18 µM while introducing cooperativity.^1, 11^ In contrast, ITC showed that human mRec binds Ca^2+^ with a ∼6-fold higher apparent affinity than nmRec (1.41 vs 8.12 µM). This comparison should be interpreted with care. The one-set-of-sites K_D_ of nmRec is an average over two sites with widely different affinities, and ITC-derived apparent affinities of mRec tend to be higher than those obtained by chelator competition or fluorescence methods. A direct comparison performed with the same technique is therefore more informative. Using ITC at the same temperature and ionic strength, and a comparable degree of myristoylation (80–90%), bovine mRec was reported to bind Ca^2+^ with K_D_ = 6.1 ± 2.1 µM and N = 2.17 ± 0.13,^16^ about 4-fold weaker than human mRec (**Table 3**). The thermodynamic signature also differed: human mRec displayed a larger enthalpic contribution (ΔH = −20.6 vs −14.2 kJ/mol) and a comparable favorable entropic term (−TΔS = −13.1 vs −15.5 kJ/mol), resulting in a more favorable binding free energy (ΔG = −33.6 vs −29.7 kJ/mol). It should be noted that the two studies used different buffers (Tris-HCl here, HEPES-KOH in the bovine study), and that any proton exchange coupled to Ca^2+^ binding contributes to the observed enthalpy in a buffer-dependent manner; the comparison of ΔH values across the two datasets is therefore indicative, whereas the comparison between mRec and nmRec reported here, performed in the same buffer, is not affected by this limitation. Since the human preparations were only ∼75% myristoylated, the difference between the fully myristoylated orthologs is, if anything, underestimated.

The higher apparent affinity of human mRec is consistent with a less stable Ca^2+^-free T state, in which the energetic cost of the myristoyl extrusion is reduced. Several observations support this view. First, the entropic gain associated with Ca^2+^ binding to mRec, absent in nmRec, is compatible with the release of the acyl chain and the associated hydrophobic rearrangement (Section 3.1). Second, apo nmRec already samples an N-terminal conformation close to the Ca^2+^-bound state, and myristoylation profoundly reorganizes the apo protein, which is exactly the state whose stability determines the allosteric penalty (Section 3.2). Third, the Ca^2+^-induced thermal stabilization is much smaller for mRec than for nmRec (+8 vs +17 °C; Section 3.4), as expected if part of the binding energy is spent to release the myristoyl group. A pairwise alignment of the human and bovine orthologs (**Table S1**) shows that the 24 substitutions are not evenly distributed along the sequence. The Ca^2+^-coordinating loop of EF-3 is strictly conserved, consistent with the identical local structure of the Ca^2+^-loaded site detected by NMR (Section 3.2), whereas the EF-2 loop carries two substitutions (S75A, L77S) that may contribute to the different apparent affinity of this site in the two species. Notably, ten of the 24 substitutions map to the EF-1 region (residues 23–62), which flanks the N-terminal helices and contributes to the hydrophobic pocket that accommodates the myristoyl group in the Ca^2+^-free state, and three further substitutions, together with the two-residue truncation, affect the C-terminal segment. Interestingly, the C-terminal 185-194 showed a marked chemical shift variation upon addition of Ca^2+^ in EF-2. Both the EF-1 and the C-terminal regions are structural determinants of the stability of the Ca^2+^-free conformation, and their divergence provides a plausible structural basis for a different balance between the T and R states in the human protein.

While this work was in preparation, a preprint reported the crystal structures of Ca^2+^- and Ca^2+^/Zn^2+^-bound non-myristoylated hRec, together with a functional characterization of the myristoylated protein (MacCarthy et al., bioRxiv 2026, doi 10.64898/2026.03.20.713130). Consistent with our results, that study found that Ca^2+^ markedly increases the thermal stability of human mRec and that Ca^2+^ binding is cooperative. The apparent Ca^2+^ affinity measured by intrinsic fluorescence (26.8 µM) was, however, lower than our ITC estimate and similar to that of bRec measured with the same approach, highlighting once more the method dependence of apparent affinities for this system. Interestingly, the same study reported that hRec binds rod outer segment membranes at a ∼6-fold lower Ca^2+^ concentration than bRec, supporting the notion that the human ortholog may be tuned to operate at lower Ca^2+^ levels, especially in the physiological context of the membrane-bound, target-associated protein, as previously showed for the bovine ortholog.^11^

### 4.2. Myristoylation acts as a structural lock of the apo state and reshapes the energetics of Ca^2+^ binding

In bovine recoverin, the myristoyl group is sequestered in a hydrophobic pocket formed by five helices in the Ca^2+^-free state^3^ and becomes solvent-exposed upon Ca^2+^ binding, with a concomitant reorientation of the two domains.^4^ Our NMR data show that the same mechanism applies to the human protein, and further indicate that the main effect of myristoylation is exerted on the apo state rather than on the Ca^2+^-loaded one. Apo mRec yields a well-dispersed spectrum with 89.9% of assigned backbone resonances, whereas apo nmRec lacks about one third of the expected amide signals; the chemical shifts of the two apo forms differ extensively, with the largest differences in the N-terminal region. Conversely, once both EF-hands are occupied, the resonances of the metal-binding regions of mRec and nmRec are superimposable (Section 3.2). Myristoylation therefore locks the apo protein into a compact, conformationally homogeneous state, while leaving the structure of the Ca^2+^-bound sites essentially unchanged.

This view is supported by three independent observations. First, apo nmRec undergoes only minor chemical shift changes in the N-terminal region upon Ca^2+^ binding, indicating that, in the absence of the acyl chain, this region already samples a conformation close to that of the Ca^2+^-bound protein, in line with the notion that nmRec populates predominantly the relaxed state.^11^ Second, apo mRec is thermally more stable than apo nmRec, and the Ca^2+^-induced stabilization is correspondingly smaller (+8 vs +17 °C; Section 3.4), as expected if part of the binding energy is used to release the myristoyl group from its pocket. Third, the thermodynamic signatures measured by ITC differ in the way predicted by such a mechanism: Ca^2+^ binding to nmRec is enthalpy-driven and entropically unfavorable, whereas in mRec the enthalpic contribution is halved and the entropic term becomes favorable (Section 3.1), consistent with the hydrophobic rearrangement that accompanies the extrusion of the acyl chain. A comparable thermodynamic profile, with favorable enthalpic and entropic contributions, has been reported for myristoylated GCAP1, another NCS protein.^38^

The ^15^N relaxation data add a dynamic dimension to this picture. The rotational correlation times of E-Ca nmRec, Ca-Ca nmRec and apo mRec are indistinguishable (∼10 ns), showing that the spectral differences between the forms are conformational and not due to different oligomeric states. In all of them, the backbone is rigid except for the C-terminal segment, which retains ps–ns motions, and for the region flanking EF-2 and loop connecting the EF-2 and EF-3 motifs, which experiences µs–ms conformational exchange. The C-terminal segment is a variable regulatory element that tunes the Ca^2+^ sensitivity and target recognition of NCS proteins,^13^ and its persistent flexibility in all the forms examined here suggests that it remains available for such a regulatory role in the human protein.

A practical consequence of the myristoyl switch is the Ca^2+^-dependent self-association of mRec observed at the sub-millimolar concentrations required for NMR, which was reversed by adding detergent micelles (Section 3.2) and was not detected by DLS in the micromolar range (Section 3.4). The exposed acyl chain therefore requires a hydrophobic acceptor, a role played in vivo by the disc membrane, into which the myristoyl group spontaneously inserts.^39–40^ This also explains why the non-myristoylated form, although not the physiologically predominant species, is a useful reductionist model: it retains the EF-hand architecture and allows metal-binding events to be dissected independently of the conformational transitions coupled to the myristoyl switch.

### 4.3. Cd^2+^ acts as a destabilizing Ca^2+^ mimic and engages additional, non-canonical sites

Cd^2+^ and Ca^2+^ have similar ionic radii and both can be accommodated by EF-hand loops. In bovine recoverin, FT-IR showed that Cd^2+^ is coordinated by the conserved glutamate at position 12 of the EF-hand loops in a bidentate fashion, as Ca^2+^ is, and SPR demonstrated that it promotes myristoyl extrusion and membrane binding.^14^ Our data extend this observation to the human protein and define its structural consequences. At the residue level, Cd^2+^ occupies EF-3 and generates a local conformation nearly identical to the Ca^2+^-bound one (Section 3.5), and at the global level it reproduces the Ca^2+^-induced changes in secondary and tertiary structure (Section 3.3). The mimicry is, however, incomplete in three respects: higher metal concentrations are required to elicit the transition, the exposure of hydrophobic surface monitored by ANS is smaller than with Ca^2+^, and EF-2 could not be saturated before the onset of aggregation in nmRec.

The most striking difference concerns protein stability. Whereas Ca^2+^ increases the melting temperature of mRec by ∼8 °C, Cd^2+^ lowers it by ∼12 °C, and in the presence of both cations an intermediate stability is observed irrespective of the order of addition (Section 3.4). Cd^2+^ thus stabilizes a conformation that is structurally similar to the Ca^2+^-bound state but thermodynamically less stable, and above a 1:2 metal:protein ratio it promotes the formation of large, only partially reversible aggregates. Ca^2+^ and Cd^2+^ can be bound simultaneously and each cation still modifies the protein pre-loaded with the other, which argues against simple competition for the same site and points to at least partially distinct binding regions.

Beyond the EF-hand sites, our data identify a second, non-canonical Cd^2+^ interaction in the N-terminal domain. UV difference spectroscopy detected a positive absorption band around 240 nm upon addition of Cd^2+^, but not of Ca^2+^, a spectral signature diagnostic of thiolate-to-Cd^2+^ charge transfer,^19, 32^ with an amplitude corresponding to approximately one Cd–S bond per protein molecule. Consistently, NMR showed that excess Cd^2+^ broadens beyond detection the amide resonances of a cluster of N-terminal residues that includes C29, and both observations require more than four Cd^2+^ equivalents per protein. The same region also contains three consecutive glutamates (E25–E27), and binding of excess Cd^2+^ to carboxylates outside the EF-hands was previously inferred for bovine recoverin from FT-IR data.^14^ Human recoverin was also recently reported to coordinate Zn^2+^ at sites distinct from the functional EF-hands (MacCarthy et al., bioRxiv 2026), indicating that the protein surface offers metal-binding determinants beyond the canonical loops. The Cd^2+^-thiolate interaction described here is therefore a low-affinity event that occurs only once the EF-hands are saturated, and it parallels the loss of thermal stability and the onset of aggregation observed in the same concentration range (Section 3.4). It should be noted that Tris and chloride ions, and the reducing agent present in NMR samples, partially complex Cd^2+^, so that the free metal concentration is lower than the nominal one and all Cd^2+^-related parameters reported here are apparent.

A species-specific feature makes this site particularly interesting. While C39, the redox-sensitive cysteine conserved across NCS proteins, is present in both orthologs, position 29 is a cysteine in human recoverin and a serine in the bovine protein (**Table S1**). The human protein therefore carries an additional thiol, located precisely within the N-terminal stretch identified here as the secondary Cd^2+^ site, which may explain why no comparable spectroscopic feature has been reported for the bovine protein despite its characterization in the presence of Cd^2+^.^14^ Thiol chemistry at this position is functionally consequential: the conserved cysteine of NCS proteins controls the cooperativity of Ca^2+^ binding in recoverin,^41^ and its oxidation, either as a disulfide dimer or as an oxidized monomer, lowers the α-helical content and the thermal stability of the apo protein while increasing its Ca^2+^ affinity, an effect expected to slow down rhodopsin desensitization in the light.^42–43^ It is therefore notable that Cd^2+^ coordination at a thiol of the same region is likewise accompanied by a pronounced loss of thermal stability (Section 3.4), although the two processes are chemically distinct and we did not address whether they converge on a common structural mechanism.

These findings have implications beyond the structural mimicry. Cd^2+^ would not simply substitute for Ca^2+^ in the signaling cycle: by destabilizing the protein, promoting its aggregation and engaging residues in a region that includes a redox-sensitive cysteine, it could interfere with recoverin function in ways that a conservative Ca^2+^ surrogate would not.

### 4.4. Target recognition: the GRK1(1–25) peptide sensitizes human recoverin to both Ca^2+^ and Cd^2+^

The amphipathic N-terminal helix of GRK1 binds the hydrophobic groove exposed by Ca^2+^-loaded recoverin,^6^ and in the bovine protein the presence of this target increases the apparent Ca^2+^ affinity of both forms, with a particularly large effect on the low-affinity EF-2 site of nmRec.^11^ Our data show that this allosteric coupling is conserved in the human ortholog: the GRK1(1–25) peptide shifted the Ca^2+^-induced conformational transition of both nmRec and mRec towards lower metal concentrations (Section 3.6). The magnitude of the shift was larger for nmRec than for mRec, suggesting that in hRec the energetic cost of the myristoyl extrusion limits the extent to which target binding can sensitize the protein. Because the EC_50_ values refer to total metal and the protein was only partially complexed with the peptide under the conditions used, these effects are best regarded as qualitative, and are likely to be underestimated.

Direct measurement of the interaction by NMR gave a dissociation constant of ∼29 µM for the complex between nmRec and GRK1(1–25). This value falls within the range reported for the bovine protein with different techniques, which spans from about 4 to 26 µM by surface plasmon resonance, and backscattering interferometry^16^ to about 1–41 µM in another surface plasmon resonance study,^44^ and is close to the value of 17 µM recently reported for Ca^2+^-loaded human mRec by SPR (MacCarthy et al., bioRxiv 2026). The convergence of two independent measurements on the human protein, obtained in solution and on a sensor surface, supports a genuinely micromolar affinity for the isolated peptide, which in the cell is expected to be enhanced by the simultaneous presence of the membrane and of the full-length kinase.

An unexpected observation concerns the Cd^2+^ titrations. The peptide shifted not only the transition associated with the EF-hand-driven conformational change, monitored at 277 nm, but also, and to a larger extent, the more sensitive event detected at 252 nm (Section 3.6). If the latter reports on the non-canonical N-terminal Cd^2+^ site discussed in Section 4.3, this would imply that occupancy of the target groove and metal binding at that site are energetically coupled. Such a coupling is structurally plausible, as the GRK1-binding groove and the N-terminal helices are contiguous in the Ca^2+^-bound conformation,^6^ but it remains a hypothesis that requires the assignment of the 252 nm signal to be established first.

Finally, our experiments were performed in the absence of membranes. In bovine recoverin, neither the target nor the disc membrane alone is sufficient to bring the conformational transition into the physiological Ca^2+^ range, which is reached only when both are present.^11^ Extending the present analysis to the human protein in the presence of liposomes mimicking the disc membrane, and to the full-length kinase, is therefore a necessary next step to assess whether the higher apparent Ca^2+^ affinity of human mRec translates into a different operational range in the photoreceptor.

## 5. Conclusions

This work provides an integrated biophysical and structural characterization of human recoverin in solution, in both its myristoylated and non-myristoylated forms. Calorimetry, spectroscopy and solution NMR converge on a consistent picture: the two functional EF-hands are occupied sequentially, with EF-3 acting as the high-affinity site, and myristoylation exerts its main effect on the Ca^2+^-free state, which it locks into a compact and conformationally homogeneous conformation. In the human protein this reorganization is accompanied by a more favorable entropic contribution to Ca^2+^ binding and by a higher apparent affinity of the myristoylated form, at variance with the behavior described for the bovine ortholog.

We further show that Cd^2+^ acts as a partial structural mimic of Ca^2+^: it occupies EF-3 with a Ca^2+^-like geometry and elicits comparable secondary and tertiary structure changes, but requires higher concentrations, exposes less hydrophobic surface, decreases the thermal stability of the protein and promotes its aggregation. Several independent observations point to additional Cd^2+^ interactions in the N-terminal region, outside the canonical EF-hands, in a segment that includes a cluster of glutamates and a species-specific cysteine (C29). The GRK1(1–25) peptide increases the sensitivity of the protein to both cations and binds it with micromolar affinity.

To the best of our knowledge, this is the first comprehensive characterization of the structural effects of Cd^2+^ on human recoverin, and the first residue-resolved characterization of the human protein in solution in both its myristoylated and non-myristoylated forms. Beyond recoverin, our results illustrate how a toxic divalent cation can reproduce the conformational response to the physiological one while compromising the stability of the sensor, a mechanism that may be relevant to the effects of heavy metals on other EF-hand proteins of the neuronal calcium sensor family.

## Declaration of generative AI and AI-assisted technologies in the manuscript preparation process

During the preparation of this work the authors used Claude (Anthropic) in order to improve the readability and language of the manuscript. After using this tool/service, the authors reviewed and edited the content as needed and take full responsibility for the content of the published article.

