## Supplementary Figures and Tables for "Cadmium mimics calcium but destabilizes human recoverin: structural and thermodynamic consequences of myristoylation and metal binding"

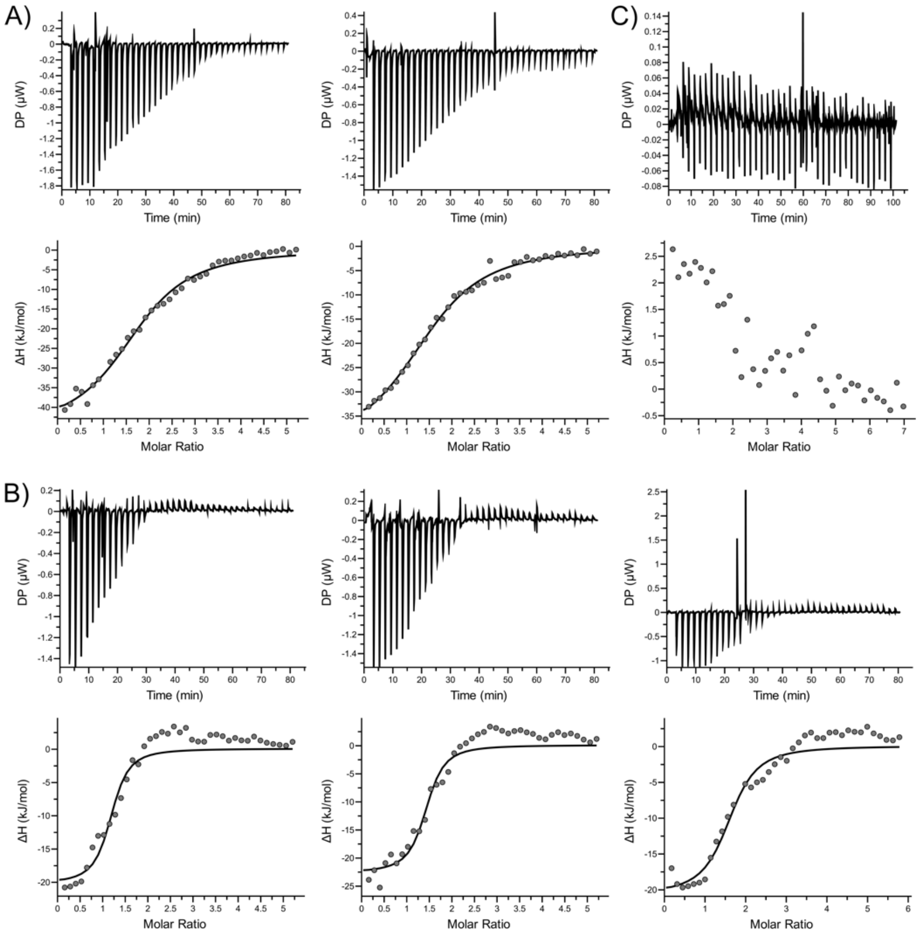


**Fig. S1. Replicates of the ITC titrations of $Ca^{2+}$ into human recoverin and blank titration. Isothermal titration calorimetry of $Ca^{2+}$ binding to non-myristoylated and myristoylated human recoverin. Replicates of** $Ca^{2+}$-titrations of nmRec (A) and mRec (B) not shown in Fig. 1 and (C) buffer used as blank. Top: raw thermogram (differential power, DP, vs time). Bottom: integrated heats per injection, normalized per mole of injectant and corrected for the heat of dilution, as a function of the $Ca^{2+}$/protein molar ratio. The solid line is the best fit to a one-set-of-sites model. Thermodynamic parameters are reported in Table 1.

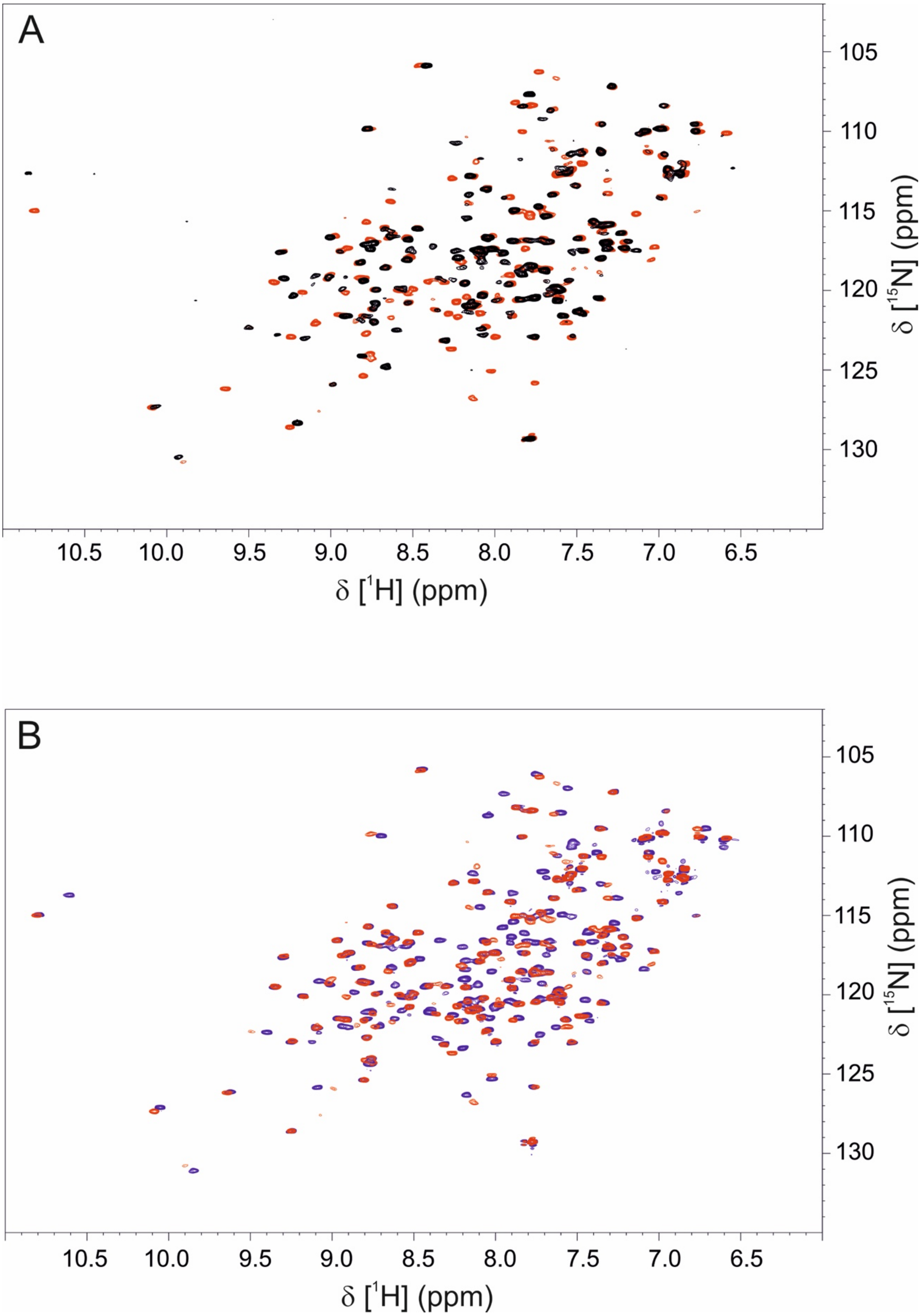


**Fig. S2. Interaction of recoverin with $Ca^{2+}$ by NMR. (A) Overlay** of $^{1}H$-$^{15}N$ HSQC of apo nmRec (black) with E-Ca nmRec (red). (B) Overlay of $^{1}H$-$^{15}N$ HSQC of E-Ca nmRec (red) with Ca-Ca nmRec (blue). The $^{1}H$-$^{15}N$ HSQC were performed on 500 MHz Bruker spectrometer at 310 K. nmRec was in 20 mM Tris-HCl pH 7.1, 150 mM NaCl, 1 mM DTT, 10% $D_2O$.

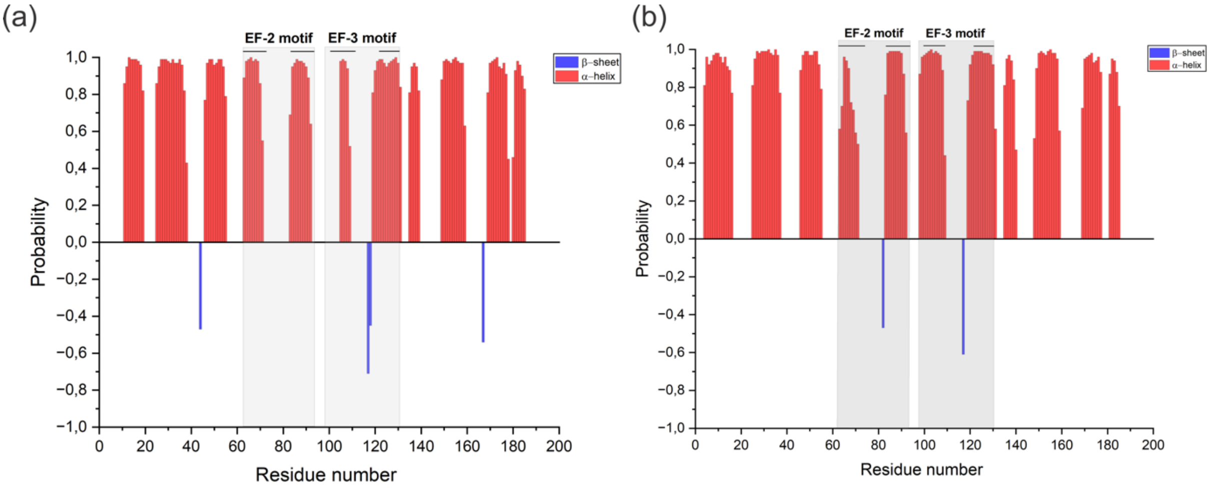


**Fig. S3. Secondary structure of human recoverin.** Chemical shift-based prediction, as a function of residue number, of the secondary structure elements by TALOS-N. Blue bars represent β-strands and red bars α-helices. (A) Ca-Ca nmRec and (B) apo mRec.

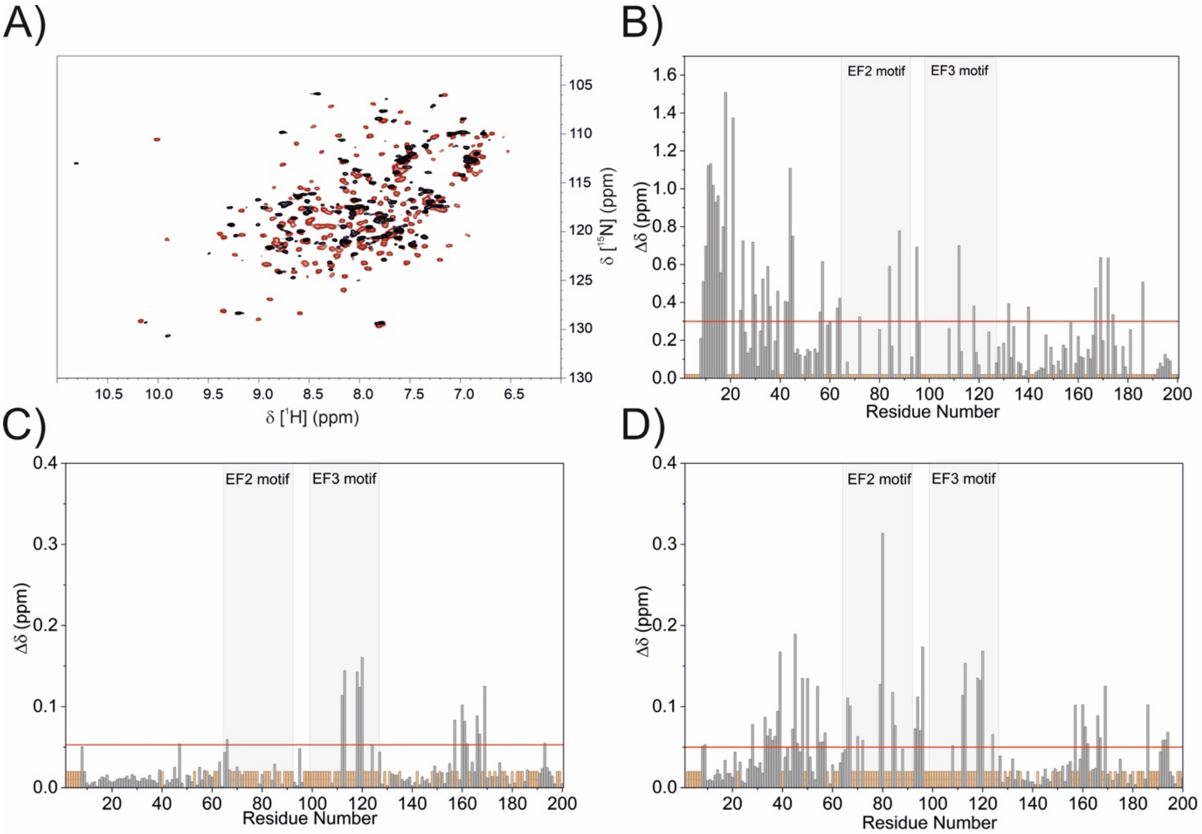


**Fig. S4. Apo mRec atomic level characterization.** (A) Overlay between $^{1}H$-$^{15}N$ HSQC spectra of apo nmRec (black) and apo mRec (red). Combined $^{1}H$-$^{15}N$ chemical shift differences (Δδ) between (B) apo nmRec and apo mRec; (C) apo nmRec and E-Ca nmRec; and (D) apo nmRec and Ca-Ca nmRec as a function of residue. The average values plus a standard deviation is shown as red line. Proline residues and residues for which the assignments are missed in one the two forms are shown as orange bars.

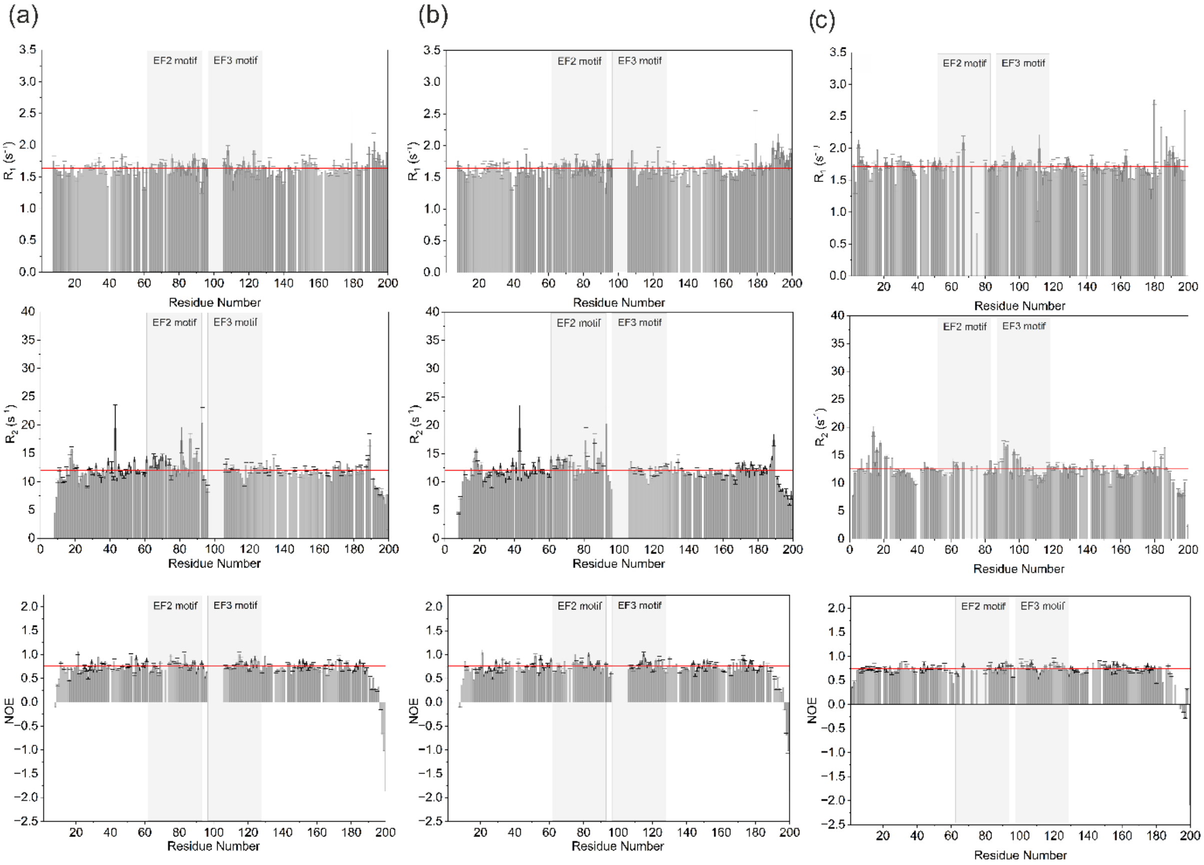


**Fig. S5. Backbone $^{15}N$ relaxation of human recoverin.** (A) $^{15}N$ $R_1$ (top), $R_2$ (middle) and steady-state $\{^1H\}$-$^{15}N$ NOE (bottom) as a function of residue number for Ca-Ca nmRec, (B) E-Ca nmRec, (C) apo mRec at 310 K and 500 MHz. Red lines indicate average values. EF-2 (residues 63–93) and EF-3 (residues 98–131) motifs are indicated as grey boxes.

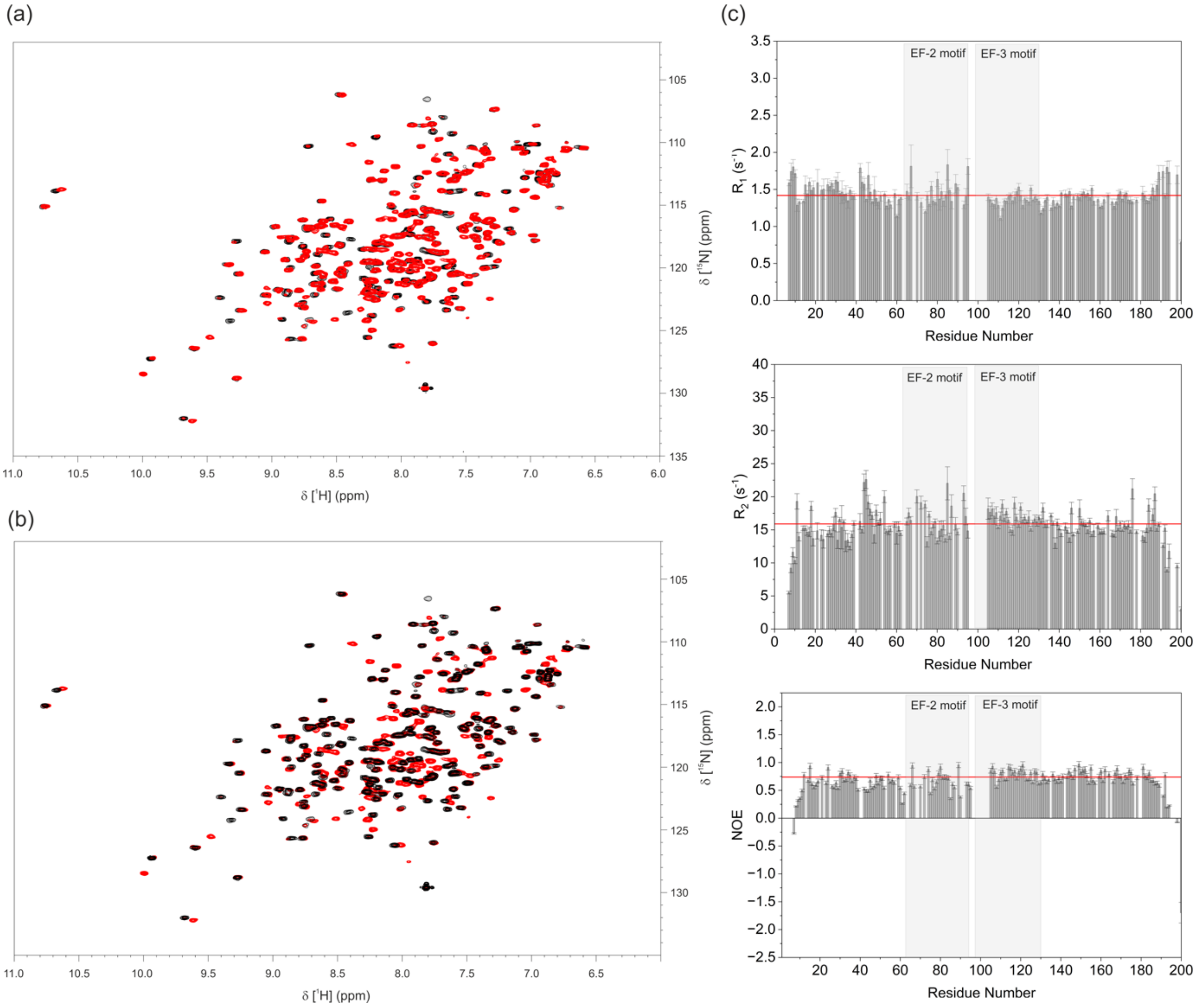


**Fig. S6. $Ca^{2+}$-induced self-association of myristoylated recoverin and effect of detergent.** (A) Overlay between $^{1}H$-$^{15}N$ HSQC spectra of apo mRec (black) and in the presence of 2 equivalents of $Ca^{2+}$ (red). The disappearance of most of the amide signals beyond detection is indicative of protein aggregation. (B) As in (A), in the presence of 25 mM n-octyl-β-D-glucopyranoside. (C) $^{15}N$ $R_1$ (top), $R_2$ (middle) and steady-state $\{^{1}H\}$-$^{15}N$ NOE (bottom) as a function of residue number for Ca-Ca mRec in the presence of 25 mM n-octyl-β-D-glucopyranoside, recorded at 310 K and 500 MHz. Red lines indicate average values. EF-2 (residues 63–93) and EF-3 (residues 98–131) motifs are indicated as grey boxes.

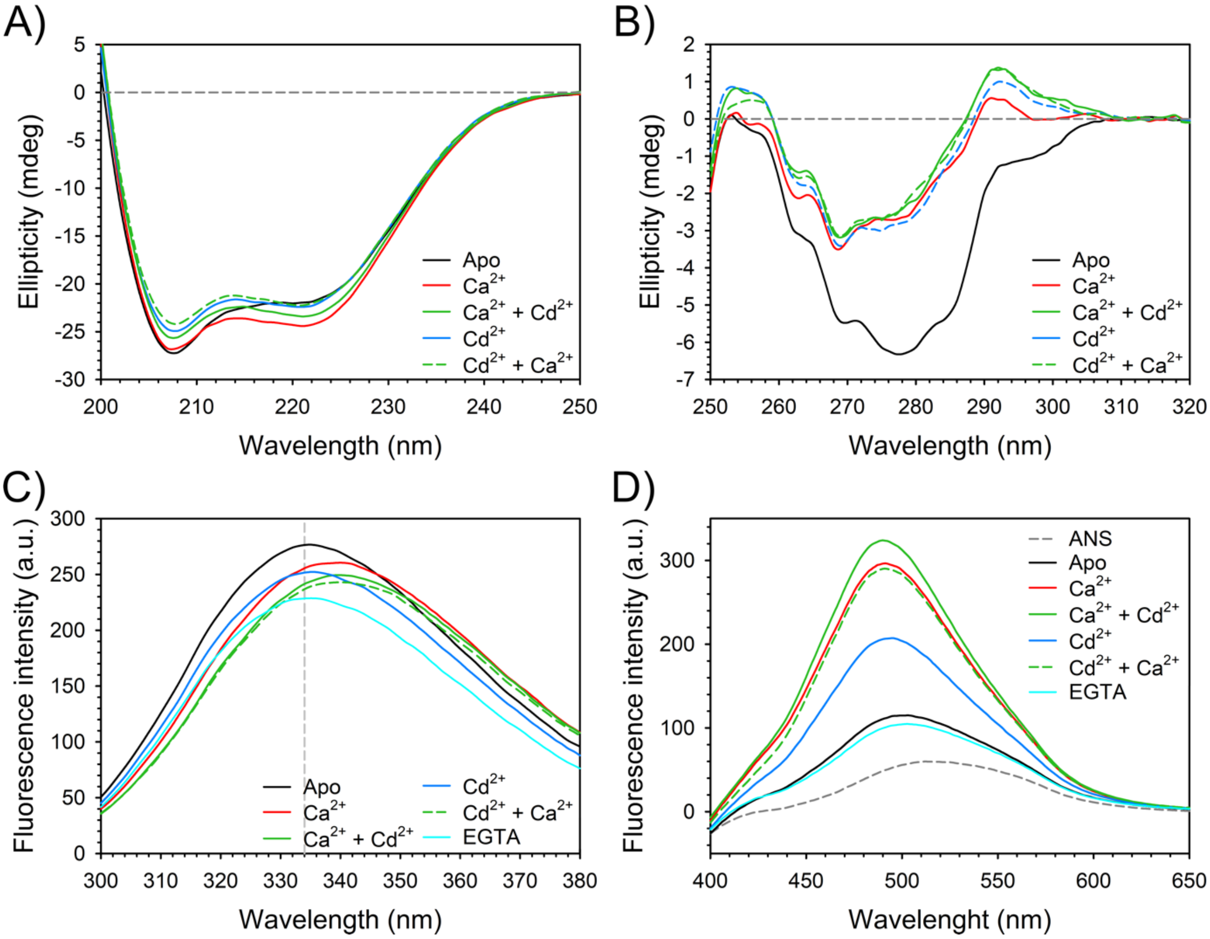



**Fig. S7. Structural effects of sequential $Ca^{2+}$ and $Cd^{2+}$ addition on human mRec.** Spectra of apo mRec (black) and after addition of $Ca^{2+}$ (red), $Ca^{2+}$ followed by $Cd^{2+}$ (green, solid), $Cd^{2+}$ (blue) and $Cd^{2+}$ followed by $Ca^{2+}$ (green, dashed). (A) Far-UV CD spectra of 9 µM mRec with 167 µM $CaCl_2$ and/or 117 µM $CdCl_2$. (B) Near-UV CD spectra of 30 µM mRec with 500 µM $CaCl_2$ and/or 350 µM $CdCl_2$. (C) Intrinsic Trp fluorescence emission spectra ($\lambda_{ex}$ = 290 nm) of 1 µM mRec with 16.6 µM $CaCl_2$ and/or 11.6 µM $CdCl_2$ and upon addition of 100 µM EGTA (cyan). (D) ANS fluorescence emission spectra ($\lambda_{ex}$ = 380 nm) of 2 µM mRec in the presence of 30 µM ANS (dark grey, dashed) with 33.2 µM $CaCl_2$ and/or 23.2 µM $CdCl_2$ and upon addition of 200 µM EGTA (cyan)

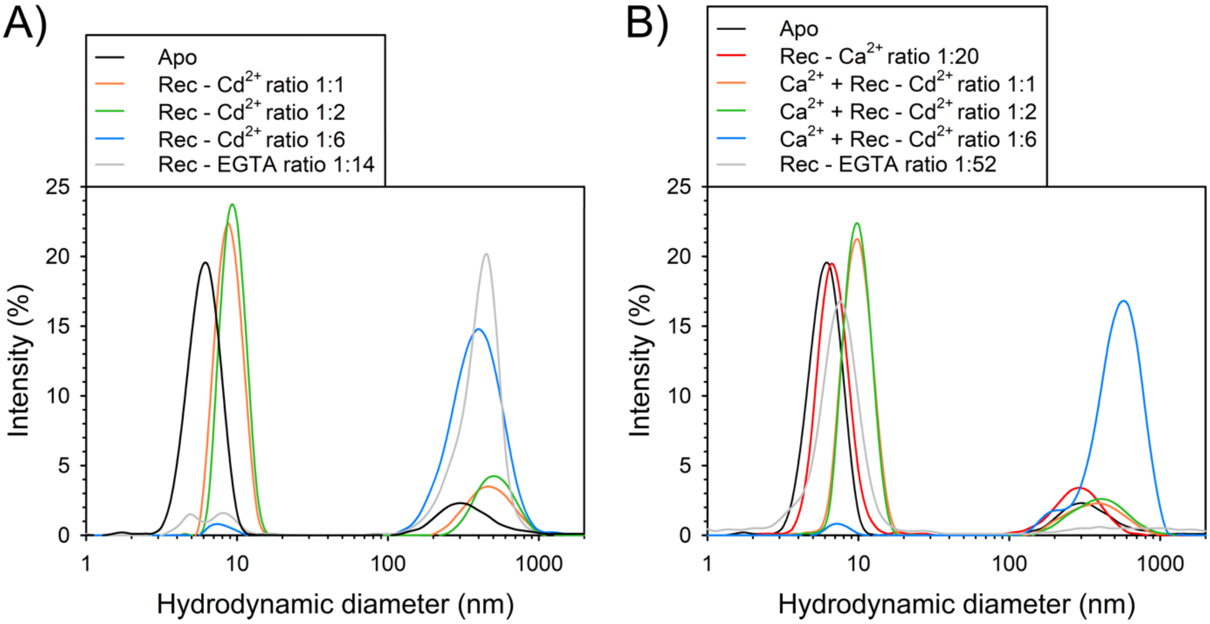


**Fig. S8. $Cd^{2+}$-induced changes in the size distribution of human mRec monitored by dynamic light scattering.** (A) Intensity-weighted size distribution of mRec in the absence of $Ca^{2+}$ (black) and after addition of $Cd^{2+}$ at mRec:$Cd^{2+}$ molar ratios of 1:1 (orange), 1:2 (green) and 1:6 (blue), and after addition of $\geq$2-fold molar excess EGTA compared to the total metal concentration (grey). (B) Intensity-weighted size distribution of mRec in the absence (black) and in the presence of $Ca^{2+}$ at mRec:$Ca^{2+}$ molar ratio of 1:20 (red) and after addition of $Cd^{2+}$ at mRec:$Cd^{2+}$ molar ratios of 1:1 (orange), 1:2 (green) and 1:6 (blue), and after addition of $\geq$2-fold molar excess EGTA compared to the total metal concentration (grey). Mean hydrodynamic diameter, polydispersity index and mean count rate are reported in Table S4.

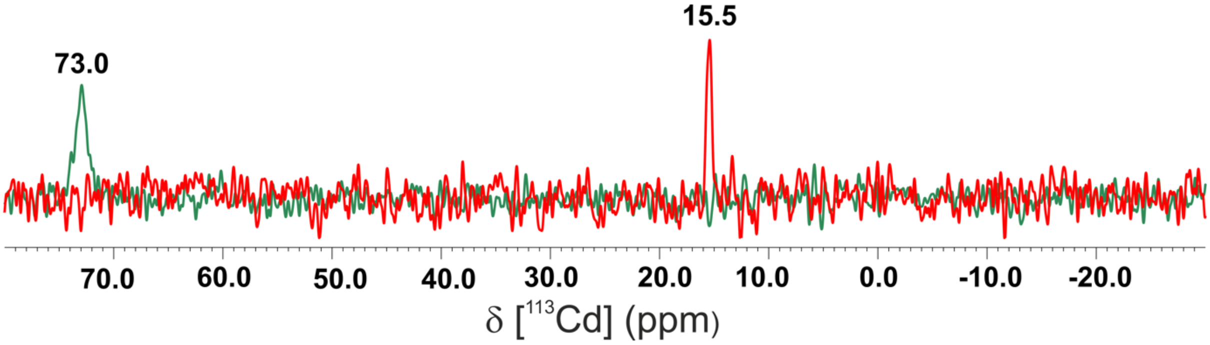


**Fig. S9. 1D $^{113}Cd$ NMR spectrum acquired on a Bruker Avance 600 MHz equipped with a BBO (direct observe) probe head recorded on a $^{15}N$ labelled nmRec:$Cd^{2+}$ mixture at a 1:4 protein-to-metal ratio, (red).** The concentration of $^{15}N$ labelled nmRec was about 200 µM. 1D $^{113}Cd$ NMR spectrum acquired on Cd-containing buffer in the absence of protein is shown in green. The 1D $^{113}Cd$ NMR spectra were acquired on a Bruker Avance 600 MHz equipped with a BBO (direct observe) probe head with acquisition time 0.58 s, inter-pulse delay 4.4 s, and approximately 32 k complex points over a 27 kHz spectral window at 310 K. Chemical shifts are referred vs external 0.1 M $Cd(ClO_4)_2$ $[Cd(H_2O)^{2+}]$ (0 ppm).

### Supplementary tables

**Table S1. Sequence differences between human and bovine recoverin.** Pairwise global alignment of human (UniProt P35243) and bovine (UniProt P21457) recoverin performed with EMBOSS Needle (EBLOSUM62 matrix, gap open 10, gap extend 0.5, end gaps not penalized): 176/202 identical positions (87.1%), 190/202 similar positions (94.1%). Substitutions are reported as human residue, position in the human sequence, bovine residue. Regions are defined according to the EF-hand assignment used throughout this work.

| Region<br>(hRec numbering) | n | Substitutions (hRec–position–bRec) |
| --- | --- | --- |
| N-terminal helices (1–22) | 0 | — |
| EF-1 (23–62) | 10 | S24T, C29S, D38E, T41S, Q46R, Q48E, S51T, A54S, D59E, T60A |
| EF-2 (63–93) | 2 | S75A, L77S |
| Interdomain linker (94–97) | 1 | T94S |
| EF-3 (98–131) | 1 | M127T |
| EF-4 (132–170) | 7 | T134S, V138T, L140H, D143E, K157G, Y158F, N162K |
| C-terminal segment (171–200) | 3 | M197L, N199E, A200K; bRec carries two additional C-terminal residues (K201, L202) |
| **$Ca^{2+}$-coordinating loops** | | **EF-2 loop (74–85): S75A, L77S; EF-3 loop (110–121): none** |

**Table S2. NMR experiments acquired on human recoverin.** Parameters for NMR measurements. The buffer of the NMR samples is 20 mM Tris-HCl, 150 mM NaCl, 1 mM DTT, pH 7.1 and 10 % $D_2O$ buffer. The experiments acquired on Ca-Ca mRec were in the presence of n-octyl-β-D-glucopyranoside).

| **Experiments** | **Time domain data size (points)** | | | **Spectral width (ppm)** | | | **T (K)** | **ns** | **D1 (s)** | **Magnetic Field (MHz)** |
| --- | --- | --- | --- | --- | --- | --- | --- | --- | --- | --- |
| | $t_1$ | $t_2$ | $t_3$ | F3 | F2 | F1 | | | | |
| **HNCA** | 2048 | 48 | 96 | 14 ($^{1}H$) | 40 ($^{15}N$) | 32 ($^{13}C$) | 303.310 | 16 | 1.1 | 950.500 |
| **HNCO** | 2048 | 48 | 80 | 14 ($^{1}H$) | 40 ($^{15}N$) | 14 ($^{13}C$) | 303.310 | 8 | 1.1 | 950.500 |
| **HNCOCA** | 2048 | 48 | 96 | 14 ($^{1}H$) | 40 ($^{15}N$) | 32 ($^{13}C$) | 303.310 | 32 | 1.1 | 950.500 |
| **HNCACO** | 2048 | 48 | 80 | 14 ($^{1}H$) | 40 ($^{15}N$) | 14 ($^{13}C$) | 303.310 | 32 | 1.1 | 950.500 |
| **HNCACB** | 2048 | 48 | 102 | 14 ($^{1}H$) | 40 ($^{15}N$) | 70 ($^{13}C$) | 303.310 | 32 | 1.1 | 950.500 |
| **CBCACONH** | 2048 | 48 | 102 | 14 ($^{1}H$) | 40 ($^{15}N$) | 70 ($^{13}C$) | 303.310 | 24 | 1 | 950.500 |
| **$^{15}N$ $R_1$, $R_2$ [a]** | 1024 | 128 | - | 16 | 38 | - | 310 | 16 | 3 | 500 |
| **steady-state $\{^{1}H\}$-$^{15}N$ NOE** | 1024 | 128 | - | 16 | 38 | - | 310 | 16 | 3 | 500 |
| **15N-HSQC[bc]** | 2048 | 200 | - | 18 ($^{1}H$) | 40 ($^{15}N$) | - | 310 | 16 | 1.2 | 500 |

**Table S3. Summary of $Ca^{2+}$- and $Cd^{2+}$-induced conformational transitions and thermal stability of human nmRec and mRec monitored by fluorescence and CD spectroscopy.** $\lambda_{em}^{max}$ refers to the wavelength at which Trp ($\lambda_{ex}$ = 290 nm) or ANS ($\lambda_{ex}$ = 380 nm) exhibit their maximal fluorescence emission. $T_m$ values were determined by fitting far-UV CD thermal denaturation profiles (208 nm) to a two-state model and are reported ± standard error of the fit; $Ca^{2+}$ + $Cd^{2+}$ and $Cd^{2+}$ + $Ca^{2+}$ indicate the order of addition. Dashes indicate conditions not tested.

| **Protein** | Condition | **Trp $\lambda_{em}^{max}$** | **ANS $\lambda_{em}^{max}$** | **$T_m$ (°C)** |
| --- | --- | --- | --- | --- |
| **mRec** | ANS alone | - | 512 | - |
| | Apo | 334 | 502 | 69.91 ± 0.06 |
| | $Ca^{2+}$ | 339 | 491 | 77.74 ± 0.10 |
| | $Ca^{2+}$ + $Cd^{2+}$ | 340 | 490 | 67.94 ± 0.03 |
| | $Cd^{2+}$ | 335 | 495 | 58.35 ± 0.10 |
| | $Cd^{2+}$ + $Ca^{2+}$ | 340 | 492 | 68.06 ± 0.03 |
| | + EGTA | 335 | 502 | - |
| **nmRec** | Apo | - | - | 68.01 ± 0.04 |
| | $Ca^{2+}$ | - | - | 85.06 ± 0.17 |

**Table S4. DLS analysis of $Cd^{2+}$-induced size changes in human mRec.** Mean hydrodynamic diameter, number of measurements [n], polydispersity index (PdI), mean count rate (MCR) and peak area of apo and $Ca^{2+}$-bound mRec at the indicated mRec:$Cd^{2+}$ molar ratios and after further addition of 2-fold excess EGTA with respect to the total metal concentration. Values are mean ± SD of [n] measurements.

| Condition | **Size (nm) [n]** | **Polydispersity index** | **Mean count rate (kcps)** | **Peak area (%)** |
| --- | --- | --- | --- | --- |
| **Apo** | 6.16 ± 0.57 [40] | 0.29 ± 0.03 | 68.7 ± 6.0 | 82.7 ± 5.1 |
| **Rec - $Cd^{2+}$ 1:1** | 8.97 ± 0.23 [23] | 0.35 ± 0.02 | 260.1 ± 23.1 | 78.8 ± 2.2 |
| **Rec - $Cd^{2+}$ 1:2** | 9.52 ± 0.30 [24] | 0.36 ± 0.03 | 252.4 ± 20.1 | 78.3 ± 3.3 |
| **Rec - $Cd^{2+}$ 1:6** | 256.0 ± 32.3 [34] | 0.24 ± 0.17 | 3273.9 ± 1080.8 | 98.3 ± 4.0 |
| **Rec - EGTA 1:14** | 6.39 ± 1.9 [9] | 0.62 ± 0.22 | 25.6 ± 0.2 | 40.5 ± 29.7 |
| **Rec - $Ca^{2+}$ 1:20** | 6.94 ± 0.44 [21] | 0.33 ± 0.05 | 67.0 ± 7.5 | 78.0 ± 3.2 |
| **$Ca^{2+}$ + Rec - $Cd^{2+}$ 1:1** | 10.05 ± 0.45 [22] | 0.32 ± 0.07 | 135.7 ± 11.0 | 82.3 ± 3.9 |
| **$Ca^{2+}$ + Rec - $Cd^{2+}$ 1:2** | 10.01 ± 0.44 [22] | 0.32 ± 0.09 | 138.0 ± 21.4 | 81.2 ± 4.7 |
| **$Ca^{2+}$ + Rec - $Cd^{2+}$ 1:6** | 533.7 ± 149.1 [25] | 0.26 ± 0.09 | 2963.8 ± 1165.6 | 97.5 ± 8.1 |
| **Rec - EGTA 1:52** | 7.16 ± 1.99 [38] | 0.29 ± 0.06 | 17.2 ± 1.1 | 86.1 ± 13.2 |
